# Empathic pain elicits brain–body state matching in mice

**DOI:** 10.64898/2026.12.11.773035

**Authors:** Krysten O’Hara, Jie Zhang, Parnaz Rezaie Boroon, Sarah van Dijk, Jasmine Zemlin, Nikki Keisler, Sabrena Tuy, Christopher Bridges, Dottie Dothard, Daniel M. Ferrer, Hays Hopkins, Guillaume Urtecho, Ina A. Stelzer, Lindsey Burnett, Jack Gilbert, Monique L. Smith

**Author notes:** Krysten O’Hara and Jie Zhang contributed equally. Parnaz Rezaie Boroon and Sarah Van Dijk contributed equally.

## Abstract

Empathy, the capacity to perceive and share another’s internal state, is one of the defining features of social life, and is critical for health and wellbeing. The neural mechanisms of empathy related behaviors, like state matching, are increasingly understood. Yet the whole-body physiological consequences of state matching are unknown. Here, we compared behavioral, neural, metabolic, immune, and fecal microbial responses following our social transfer of pain paradigm. During this state matching assay mice with inflammatory pain socially interact with a familiar uninjured ‘bystander.’ After a one hour interaction bystanders developed mechanical hypersensitivity matching the pain partner and showed increased activity across several brain areas implicated in brain-body signaling. Immediately after the interaction, serum metabolic profiles of pain and bystander mice showed similar changes in tryptophan-related metabolites, N-acyl amides, and acylcarnitines. Circulating immune profiles also matched at this time point, including increased serotonin transporter expression on T and B cells, but the immune profile of pain mice diverged at 4h. At this time point the partners also showed similar shifts in the fecal microbiome, including increases in Lachnospirales and Oscillospirales that persisted to 24h, outlasting bystander hypersensitivity. Together, these findings show that empathy-related state matching extends across the brain and body.

## Introduction

Social behavior is essential to survival across species, reshaping not only what animals do, but how their bodies function [1, 2]. Recognizing another’s distress can prompt individuals to avoid danger, seek social contact, or care for an injured partner [3–5]. For example, ants detect and treat infected nestmates to improve colony survival [6] and prairie voles groom distressed conspecifics as a form of consolation [7, 8]. During social interactions, individuals can also come to share internal states, a core component of empathy termed state matching [5, 9]. In humans, partners’ physiology couples during empathy for pain, including autonomic activity [10] and this coupling tracks with reported empathy and pain relief [10]. In rodents, state matching has been demonstrated through socially acquired fear and pain [11–13]. During the social transfer of pain, we showed that uninjured ‘bystander’ mice develop similar pain hypersensitivity following exposure to social partners experiencing inflammatory pain or drug withdrawal [14,16].

Pain and empathy for another’s pain engage similar neural circuits across species. In humans, the anterior cingulate cortex (ACC) and anterior insula (AI) respond to both directly experienced pain and to empathy for another’s pain [15]. In mice, the same regions are strongly activated in bystanders following the social transfer of pain [16], and activity within the ACC is required for the acquisition of this hypersensitivity [16, 17]. These studies build upon a growing body of literature focused on the neural mechanisms of state matching [4, 5, 13, 16, 17]. However, relatively little is known about the role of peripheral systems during state matching.

Social experiences can influence a wide range of affective states and peripheral physiological processes. Hostile marital interactions delay wound healing [18], and social isolation accelerates tumor growth in a mouse model of breast cancer [19]. Similarly, social stress alters metabolite abundance and fecal microbial composition [20]. Circulating metabolite profiles reflect lipid signaling, cellular energy use, immune regulation, and host-microbe interactions. Some peripherally circulating metabolites can also act as precursors for neurotransmitter synthesis, including tryptophan, an essential amino acid obtained from the diet that used by the brain and gut to synthesize serotonin [PMID: 33804088]. The availability of tryptophan for brain uptake depends in part on its circulating concentration relative to competing large neutral amino acids [21]. In addition, microbial metabolism of tryptophan produces indoles that influence immune activation and inflammation throughout the body [22]. Injection of MDMA, which increases both central and peripheral serotonin [23] facilitates the acquisition of socially transferred pain, an effect which is reproduced with centrally increased serotonin release [17]. These converging lines of evidence suggest that circulating metabolites, immune function, and the fecal microbiome may contribute to pain state matching, potentially through their shared influence on serotonin signaling across the brain and body.

Here, we asked whether the social transfer of pain engages brain regions implicated in monitoring and responding to peripheral signals, and whether bystanders share a peripheral physiological state with their injured partners. We found that after a one-hour social interaction, bystanders displayed mechanical hypersensitivity comparable to their injured partners’ and this was accompanied by increased activity in brain regions involved in brain-body signaling. Circulating metabolites, immune cell profiles and gut microbial composition matched in pain and bystander mice, with distinct time courses across systems. Together, these findings reveal that an uninjured mouse and a partner in pain come to match in aspects of their neural activity and peripheral physiology, extending state matching across the brain and body.

## Results

### Social interaction with a mouse in pain leads to sustained hypersensitivity

Following a one-hour social interaction (0h) with a mouse experiencing localized inflammatory pain (‘pain’) via intraplantar hindpaw injection of Complete Freund’s Adjuvant (CFA), familiar ‘bystander’ partners (Fig. 1a) developed mechanical hypersensitivity that lasted between 4 and 24h after separation from the mouse in pain (Fig. 1b,c). Mechanical thresholds of bystander and pain mice dropped by 56 to 73%, and they did not significantly differ at 0h or 4h. No changes were seen in the mechanical thresholds of mice that socially interacted in the absence of pain (Control; Fig. 1a–c).

**Figure 1.**
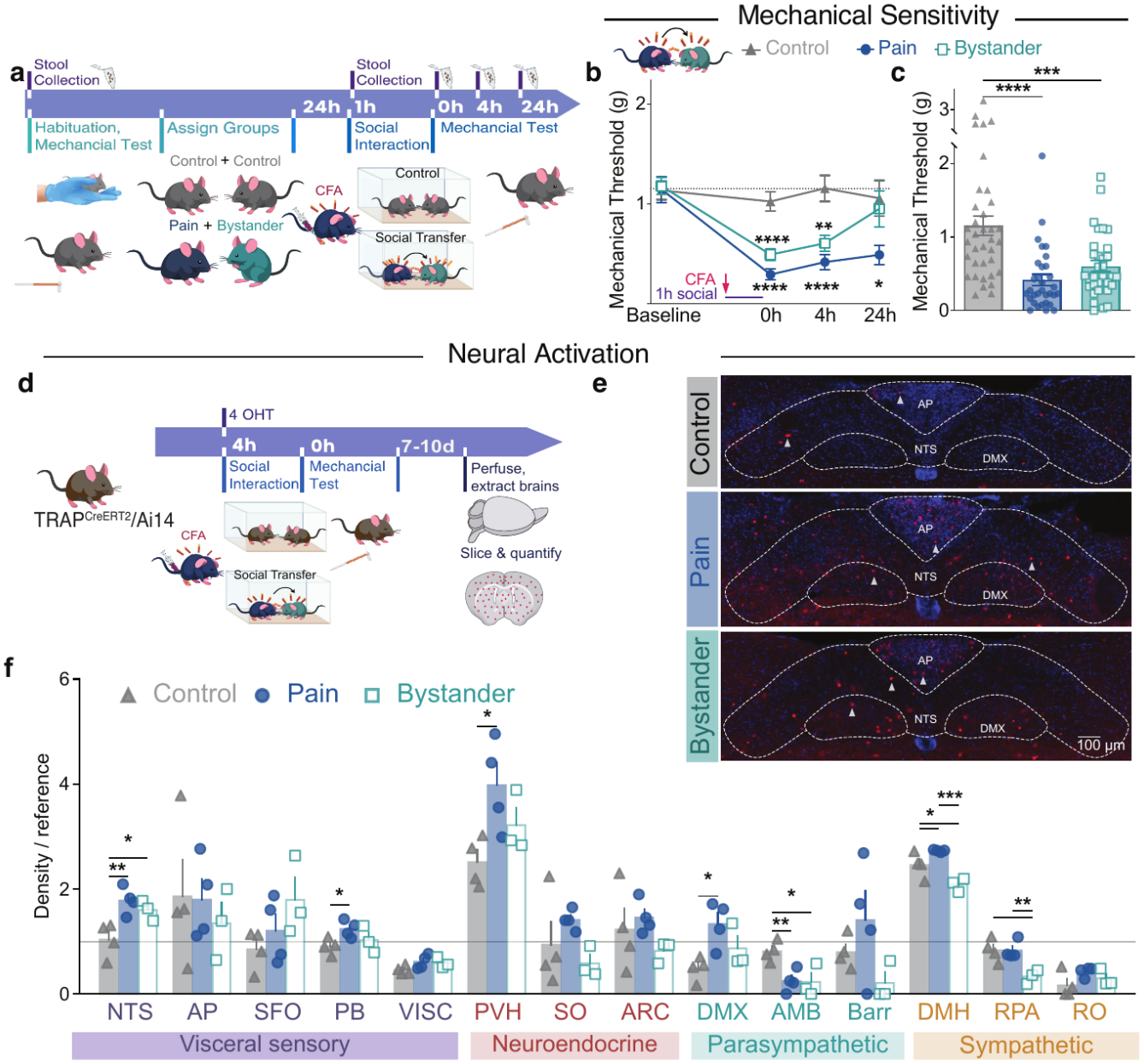
Social transfer of pain produces hypersensitivity in bystanders and recruits visceral and autonomic nodes of the brain. (a) Study timeline. (b) Mechanical threshold (g) from baseline to 24h for control, pain and bystander mice; mean ± SEM. All mice in the later figures (serum, CyTOF and microbiome cohorts): n = 44 per group at baseline and 0h, 28 at 4h and 16 at 24h. (c) Mechanical threshold at 0h; bars are mean ± SEM and points are individual mice (n = 44 per group). (d) TRAP2 timeline: 4-hydroxytamoxifen at the start of a 4h interaction, perfusion 7 to 12 days later (e) Example sections of the caudal medulla (AP, area postrema; NTS, nucleus of the solitary tract; DMX, dorsal motor nucleus of the vagus) from a control, pain and bystander mouse: tdTomato in red, DAPI in blue. Scale bar, 100 µm. (f) TRAP labelling across nodes of central autonomic control: object density in each region divided by the mean density across five reference regions that do not respond to either manipulation (grey line). Bars are mean ± SEM and points are individual mice (n = 4 control, 4 pain, 3 bystander). Region labels are coloured by functional group: visceral sensory (NTS; AP; SFO, subfornical organ; PB, parabrachial nucleus; VISC, visceral area), neuroendocrine (PVH, paraventricular hypothalamic nucleus; SO, supraoptic nucleus; ARC, arcuate hypothalamic nucleus), parasympathetic (DMX; AMB, nucleus ambiguus; Barr, Barrington’s nucleus) and sympathetic (DMH, dorsomedial hypothalamus; RPA, raphe pallidus; RO, raphe obscurus). Lines above the bars mark planned pairwise contrasts; *p < 0.05, **p < 0.01, ***p < 0.001. Tests, exact n, correction families and notation for every panel are in Supplementary Table S3. All 42 contrasts for f are in Supplementary Table S1.

### Pain state matching activates brain regions that sense and regulate peripheral physiology

To determine whether shared pain was accompanied by increased neural activity in regions associated with sensing and regulating bodily states, we used TRAP2×Ai14 mice to capture and visualize neurons activated during a 4h social interaction (Fig. 1d). We quantified tdTomato labeling across the brain after registration to the Allen Common Coordinate Framework, normalizing each region’s object density to the mean density across five reference regions that showed no detectable response to either manipulation (p > 0.47; Supplementary Table S1), and examined fourteen nodes of central autonomic control, grouped by function (Fig. 1f).

Both pain and bystander mice showed increased activation compared to controls in the nucleus of the solitary tract (NTS), where visceral input from vagal and glossopharyngeal afferents converges with descending input from the forebrain [24], showed increased activity in pain and bystanders compared to controls (Fig. 1e,f). A downstream cortical target of the NTS, the visceral area, moved in the same direction (pooled pain/bystander, 1.33-fold; Supplementary Table S1) without reaching significance in either group alone. The parabrachial nucleus, which receives direct spinal nociceptive input [25–27], was increased only in pain mice (Fig. 1f), possibly reflecting nociceptive input from the inflamed paw.

In output nodes for neuroendocrine and parasympathetic control, only pain mice displayed significant increases in activity (Fig. 1f). Labeling rose in the paraventricular hypothalamic nucleus, which drives corticotropin-releasing hormone and corticosterone [28], and in the dorsal motor nucleus of the vagus, the source of parasympathetic efferents reaching the heart and gut [29, 30]. Bystanders showed intermediate increases that did not reach significance. Pooled activity across pain and bystanders showed increases from control (1.45-fold and 2.35-fold, respectively; Supplementary Table S1). The nucleus ambiguus, the source of cardiac vagal tone [30], fell by about 70% in both groups and the two did not differ.

At sympathetic nodes, pain and bystander activity patterns diverged. In the dorsomedial hypothalamus (DMH), which drives sympathetic and neuroendocrine responses to stress [31, 32], activity was increased in pain mice and decreased in bystanders. Bystanders also fell in the medullary raphe pallidus, a direct target of the dorsomedial hypothalamus that drives sympathetic outflow to brown fat and skin [31, 32].

Neither sensory circumventricular organ in the panel, the area postrema and the subfornical organ [33], changed significantly with exposure, though these regions had fewer than 14 total cells per animal. Similarly, there were no significant differences in activity in the arcuate nucleus, which borders the median eminence and shares its access to circulating signals [34]. This suggests that the NTS response is unlikely to be driven by a blood-borne peripheral signal.

### Pain and bystander mice show immediate corresponding serum metabolic profiles

Given the engagement of brain regions involved in autonomic and neuroendocrine regulation during the social transfer of pain, we next examined circulating metabolites, which can rapidly respond to signals from the brain [35, 36]. Because bystanders acquire pain hypersensitivity within one hour, we asked whether circulating metabolites shifted in parallel in pain and bystander mice over this same period. We collected serum for untargeted liquid chromatography–tandem mass spectrometry (LC–MS/MS) immediately following the one-hour interaction (0h; Fig. 2a). At 0h, both pain and bystander mice displayed mechanical hypersensitivity relative to controls (Fig. 2b,c).

**Figure 2.**
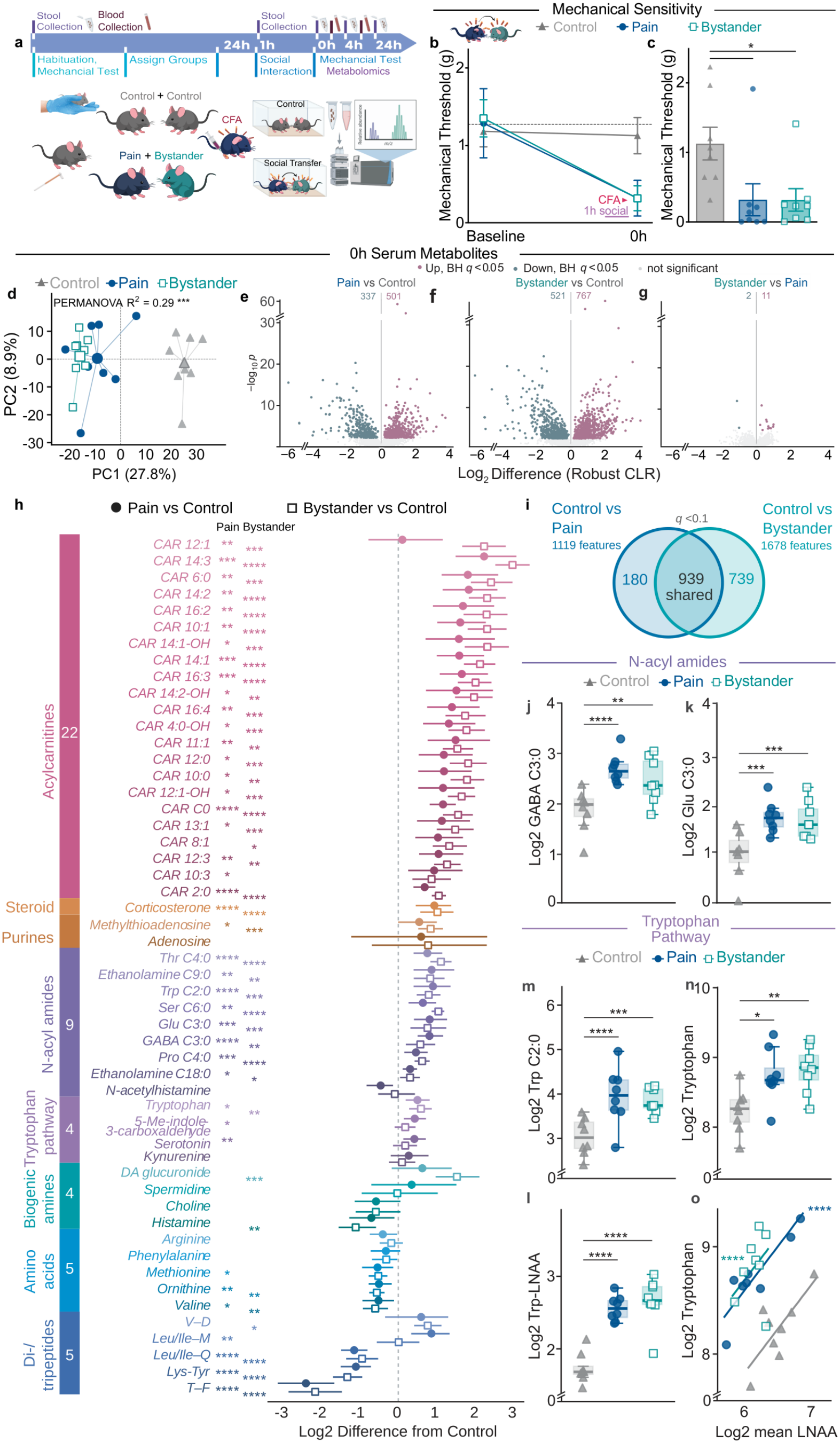
Pain and bystander mice share a serum metabolic signature immediately after the interaction. (a) Serum was collected at 0h (n = 8 per group; 24 mice from six home cages). (b,c) Mechanical threshold from baseline to 0h (b) and at 0h (c). (d) PCA of the 4,406 features detected in all 24 mice. (e to g) Differential features for pain versus control (e), bystander versus control (f) and bystander versus pain (g) among 6,396 tested features. Colored points have q < 0.05 and the numbers give features lower and higher in the first-named group: 838 (337, 501), 1,288 (521, 767) and 13 (2, 11). (h) Log2 difference from control for the 52 annotated metabolites, for pain (filled circles) and bystander mice (open squares), with 95% bootstrap confidence intervals. (i) Overlap of features differing from control at q < 0.10: 1,119 pain, 1,678 bystander and 939 shared (180 and 739 unique). (j to n) Log2 abundance of GABA C3:0 (j), Glu C3:0 (k), the tryptophan to LNAA ratio (l), Trp C2:0 (m) and tryptophan (n); points are individual mice and bars are mean ± SEM. (o) Log2 tryptophan against log2 mean LNAA (valine, methionine, phenylalanine, isoleucine) with group intercepts from the cage model. Stars in b, c, h and j to o are uncorrected p: *p < 0.05, **p < 0.01, ***p < 0.001, ****p < 0.0001. Tests, exact n, correction families and notation for every panel are in Supplementary Table S3.

We first examined the overall serum metabolic profiles of pain and bystander mice. Principal component analysis revealed overlapping profiles in pain and bystander mice, with both groups separating from controls (Fig. 2d). After accounting for shared home cage, 838 metabolic features differed from controls in pain mice and 1,288 in bystanders, whereas only 13 differed between pain and bystander mice (Fig. 2e–g, q < 0.05). Remarkably, all 701 features that differed from controls in both pain and bystander mice changed in the same direction, as did all 939 features shared at q < 0.10 (Fig. 2i).

Among annotated metabolites, carnitine and all 21 acylcarnitines showed increased relative abundance in both pain and bystander mice compared to controls, as did corticosterone (Fig. 2h). Eight of nine N-acyl amides also increased in both groups, with all eight reaching nominal significance in both. Shared decreases included the amino acids ornithine and valine, whereas di- and tripeptides and biogenic amines showed more variable responses.

The consistent increases in carnitine-related metabolites prompted us to examine whether broader chemical classes were enriched among the altered features. Among structurally annotated features, fatty esters, which include acylcarnitines, were enriched among those increased relative to controls in both groups (Fig. S1c). Shared increases extended to N-acyl amides, including conjugates of GABA and glutamate (GABA C3:0 and Glu C3:0, respectively, Fig. 2j,k). Of the annotated metabolite classes, carnitine and acylcarnitines showed the largest median increases in both groups.

Given the role of serotonin in the acquisition of socially transferred pain [17], we next examined circulating serotonin and its precursor, tryptophan. Serum serotonin increased relative to controls in both groups, although this increase reached nominal significance only in pain mice. Tryptophan competes with other large neutral amino acids (LNAAs) for transport into the brain [21], so we examined its abundance relative to the four measured competing LNAAs. Tryptophan abundance relative to these competing amino acids increased in both pain and bystander mice (Fig. 2l). Both groups also showed increased relative abundances of the N-acyl amide Trp C2:0 and tryptophan itself (Fig. 2m,n). Tryptophan remained elevated in both groups after accounting for the abundance of competing LNAAs (Fig. 2o).

Together, these findings reveal that within one hour of social interaction, uninjured bystanders acquire a serum metabolic profile resembling that of their injured partners, with particularly pronounced increases in circulating acylcarnitines and greater tryptophan abundance relative to competing amino acids.

### Pain and bystander mice share an early circulating immune response that diverges by 4h

Social experiences can rapidly alter peripheral inflammatory signaling [37]. We identified that acylcarnitines were increased in pain and bystander mice, which can activate inflammatory pathways [38]. We also saw shared increases in tryptophan, the precursor for serotonin, which regulates immune cell activation and facilitates the acquisition of socially transferred pain [17, 39]. Given these shared changes in circulating metabolites, we next asked whether bystanders also came to resemble their injured partners in their peripheral immune responses. We collected blood immediately following the one-hour social interaction (0h) or 4h later (Fig. 3a), when pain and bystander mice show mechanical hypersensitivity (Fig. 3b,c). We used high-dimensional single-cell mass cytometry (CyTOF) to characterize circulating innate and adaptive immune cell populations, their activation and differentiation states, intracellular signaling pathways, and the expression of proteins involved in serotonin sensing, uptake, synthesis, and degradation (Fig. 3d).

**Figure 3.**
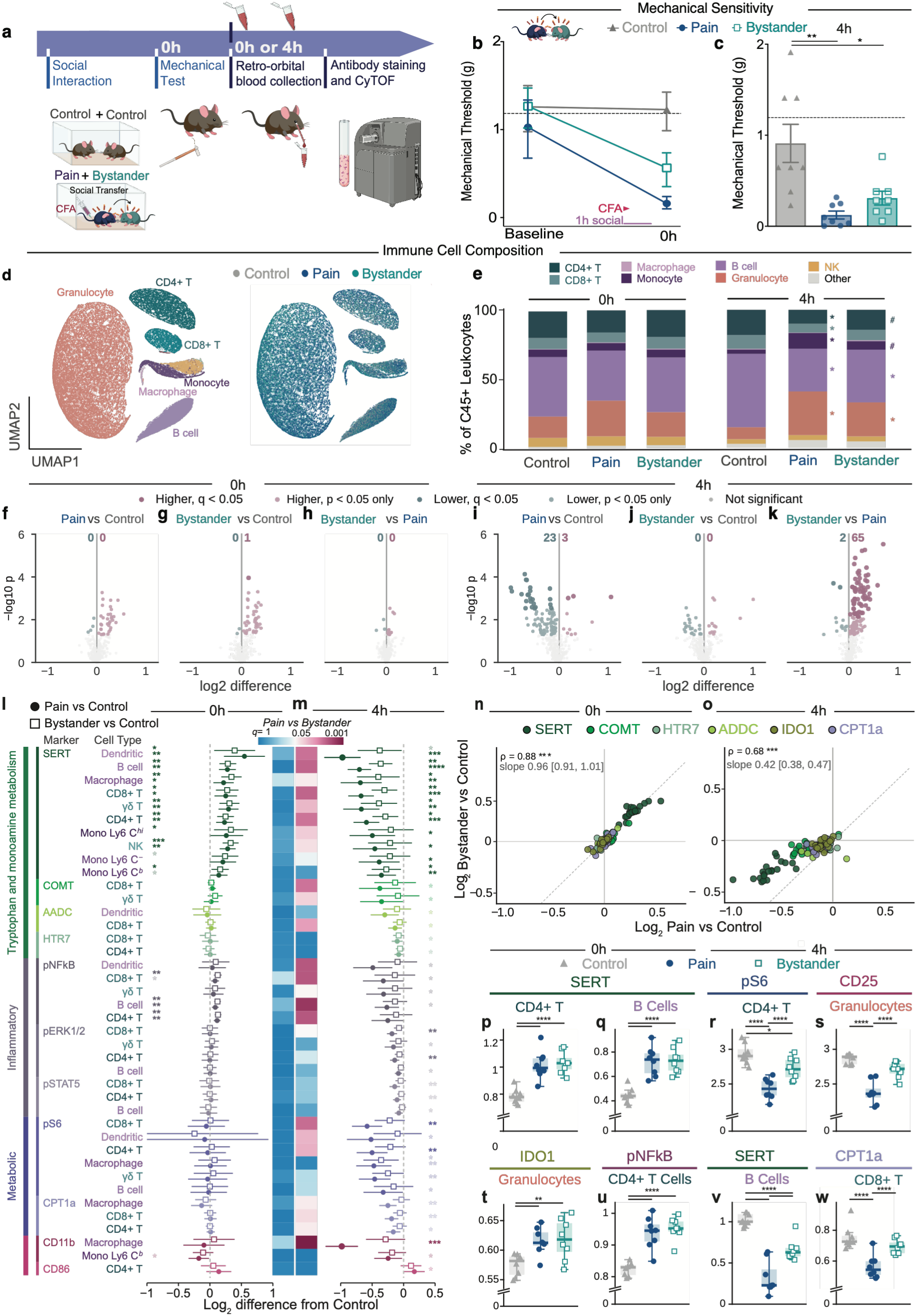
Whole-blood immune cells share a serotonin-related signature at 0h that diverges between pain and bystander mice by 4h. (a) Whole blood at 0h or 4h (n = 8 per group per time point, separate animals at 0 and 4h, six home cages per time point). (b) Mechanical threshold at baseline and 0h. (c) Mechanical threshold at 4h; dashed line, baseline average. Statistics in b and c as for Fig. 1b,c: repeated-measures ANOVA or mixed-effects model (b) and one-way ANOVA (c), Holm-Šídák comparisons to control (GraphPad Prism 11); **p < 0.01, *p < 0.05. (d) Dimension reduction (UMAPs) of whole-blood CyTOF profiles colored by immune cell population (left) and experimental group (right); one representative sample/group. (e) Leukocyte frequencies (% of CD45^+^ cells) and (f to k) marker intensities were compared between groups separately for each cell population, time point, and marker. (f to k) Volcano plots of marker median intensity per population (432 population by marker pairs) at 0h (f to h) and 4h (i to k): pain versus control (f, i), bystander versus control (g, j) and bystander versus pain (h, k). Dark points have adjusted p < 0.05 and light points p < 0.05 only; numbers give pairs lower and higher in the first-named group at q < 0.05 (0h: 0|0, 0|1, 0|0; 4h: 23|3, 0|0, 2|65). At p < 0.05 only, the counts are 2|26, 1|32 and 0|0 at 0h and 101|9, 7|6 and 9|94 at 4h. (l,m) Marker effects by population at 0h (l) and 4h (m): pain (filled circle), bystander (open square), mean and 95% confidence interval. Asterisks indicate significances for the bystander vs. control and pain vs. control contrasts. The heat strip displays q for the bystander vs. pain contrast, from q = 1 to 0.001, indicating trends towards converging vs. diverging immune response at 0 and 4h. (n,o) Bystander effect against pain effect for each pair at 0h (n) and 4h (o) for all population * SERT, COMT, DDC, HTR7, IDO1 or CPT1a pairs (132 pairs). At 0h, ρ = 0.88, Lin’s concordance correlation coefficient was 0.96 and the Deming slope was 1.00 (95% CI 0.91 to 1.09); at 4h ρ = 0.68, the concordance coefficient was 0.55 and the Deming slope was 0.45 (0.41 to 0.49). Across all 432 pairs, the Deming slope was 0.99 (0.95 to 1.04) at 0h and 0.59 (0.49 to 0.71) at 4h, with Lin’s concordance correlation coefficient 0.85 and 0.69 and Pearson r = 0.85 and 0.83. Slope intervals: cluster bootstrap resampling whole populations, 2,000 resamples. (p to w) Representative marker median intensity in selected populations per animal at 0h (p, q, t, u) and 4h (r, s, v, w): boxes show the median and interquartile range. Statistics for f to w: linear mixed-effects models with cage as a random intercept to account for co-housed animals. Pairwise group contrasts were derived from estimated marginal means using two-sided t-tests with Kenward-Roger degrees of freedom, followed by Benjamini-Hochberg (BH) correction across tests within each time point. Marker-cell population combinations with no variation in the response were not modeled. Stars (*p < 0.05, **p < 0.01, ***p < 0.001, ****p < 0.0001); stars in f to h, j and k are q (*q < 0.05, **q < 0.01). Tests, exact n, correction families and notation for every panel are in Supplementary Table S3.

The relative abundances of circulating leukocyte populations did not differ significantly between groups at 0h (Fig. 3e). By 4h, both pain and bystander mice differed from controls and from one another, with more extensive changes in leukocyte composition in pain mice (Fig. 3e). Despite the absence of detectable changes in leukocyte composition at 0h, pain and bystander mice showed parallel increases in immune marker expression relative to controls (Fig. 3f,g; 26 and 32 pairs greater at p < 0.05, one at q < 0.05), with no significant differences between the two groups (Fig. 3h). By 4h, pain mice showed widespread decreases in immune marker expression relative to controls (Fig. 3i), a pattern that was not shared by bystanders (Fig. 3j). Consequently, the immune profiles of pain and bystander mice diverged by 4h (Fig. 3k), despite both groups remaining hypersensitive.

To identify the signaling pathways underlying this early correspondence and subsequent divergence, we next examined changes in individual immune markers across cell populations (Fig. 3l,m). In these panels, asterisks beside each forest plot give the nominal p value for the pain versus control and bystander versus control comparisons, filled symbols mark those that survive correction for multiple comparisons, and the central heat map shows the corrected q value for bystander versus pain: blue marks responses that were not distinguishable between the two groups, and magenta marks responses that diverged. Given the shared increases in circulating tryptophan and acylcarnitines, we further examined six markers involved in monoamine signaling, tryptophan metabolism, and fatty acid oxidation (SERT, COMT, DDC, HTR7, IDO1, and CPT1a). Changes in these markers relative to controls were strongly correlated between pain and bystander mice at 0h, with similar magnitudes of change across immune cell populations (Fig. 3n; Lin’s concordance correlation coefficient 0.96, Deming slope 1.00, 95% CI 0.91 to 1.09). At 4h, this relationship remained positive and significant, although the slope decreased to 0.45 (95% CI 0.41 to 0.49; concordance coefficient 0.55; r = 0.86), reflecting smaller changes in bystanders relative to pain mice (Fig. 3o). Across all 432 population by marker pairs, the same pattern held: the Deming slope was 0.99 (95% CI 0.95 to 1.04) at 0h and fell to 0.59 (0.49 to 0.71) at 4h, while the correlation barely moved (r = 0.85 to 0.83). Bystanders therefore retained about 60% of the pain effect at 4h.

Immediately following the social interaction, both pain and bystander mice showed increased expression of the serotonin transporter (SERT) across multiple lymphoid and myeloid populations, including CD4⁺ T cells (Fig. 3p), B cells (Fig. 3q), CD8⁺ T cells, NK cells, and macrophages. Expression of IDO1, which directs tryptophan metabolism toward kynurenine, was also greater in granulocytes in both groups, although neither increase reached significance (Fig. 3t). As expected, expression levels of phospho-NF-κB (pNF-κB), representing activation of a master regulator of inflammation, were increased in pain mice at 0h relative to controls in T and B cells (Fig. 3l,u). Strikingly, T and B cells in bystander mice also showed increased pNF-κB relative to controls, indicating that a social interaction may be sufficient to recapitulate pain-induced inflammatory signaling in adaptive immune cells (Fig. 3l,u). By 4h, pain mice showed lower levels of phosphorylated S6 in CD4⁺ T cells (Fig. 3r) and CD25 in granulocytes (Fig. 3s) than either controls or bystanders. In contrast to the initial increase in SERT expression, B cell SERT expression was lower in both groups relative to controls at 4h, with a greater reduction in pain mice (Fig. 3v). Expression of CPT1a, a protein involved in mitochondrial fatty acid oxidation, was also lower in CD8⁺ T cells from pain mice than from controls or bystanders (Fig. 3w).

Together, these findings reveal that following social interaction with a mouse in pain bystanders share changes in inflammatory signaling and serotonin regulation across multiple immune cell populations. This physiological correspondence diminished by 4h, even as behavioral pain state matching persisted.

### Shared changes in gut microbial composition outlast behavioral pain state matching

Social experience and affective state can alter fecal microbial communities [20]. Fecal microbes also shape circulating metabolite profiles and regulate immune function [40, 41], and host physiology can in turn reshape fecal communities. Given the shared metabolic and immune changes in pain and bystander mice, we asked whether this correspondence extended to fecal microbial communities, and whether these changes persisted beyond bystander hypersensitivity.

In a new cohort of animals, we collected stool samples for metagenomic sequencing at baseline, 4h, 24h, and one week after social transfer of pain (Fig. 4a). Both pain and bystander mice showed mechanical hypersensitivity at 4h and controls remained unchanged (Fig. 4b). We first examined whether fecal microbial composition changed following state matching. We found that pain and bystanders showed changes in community composition from baseline to 4h compared to controls, with no significant difference between the two groups (Fig. 4c). Similarly, within-mouse Bray–Curtis distances between baseline and 4h were greater in both groups relative to controls (Fig. 4d). Shannon diversity increased in pain mice relative to controls, with a smaller increase in bystanders (Fig. S3b). Coprophagy was infrequent in all groups (mean 0.9 bouts per pain mouse, 0.3 per bystander and 0.6 per control; Fig. S3d).

**Figure 4.**
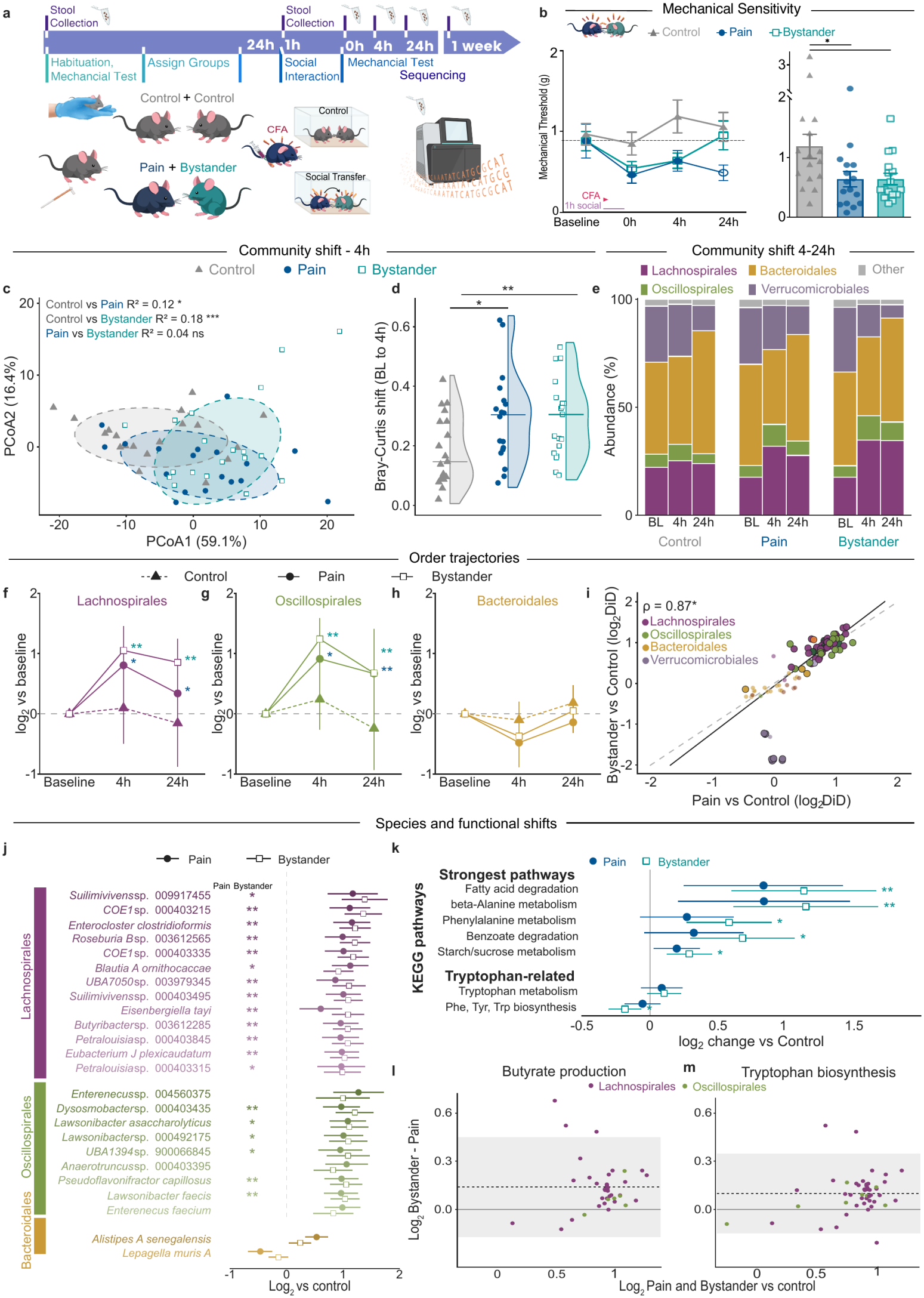
Pain and bystander mice show shared shifts in the fecal microbiome that outlast bystander hypersensitivity. (a) Study timeline. (b) Mechanical threshold at baseline, 0, 4 and 24h (left) and at 0h (right); mean ± SEM, points are individual mice. Mice with a baseline and a 4h value: 19 control, 20 pain and 20 bystander; at 24h, 15, 16 and 16. (c) Principal coordinates analysis of Bray-Curtis distances; ellipses enclose each group. Panels c and d use 56 mice (19 control, 18 pain, 19 bystander); three mice with fewer than 100,000 reads in a baseline or 4h sample were excluded (Supplementary Fig. S3a). (d) Bray-Curtis shift from baseline to 4h per mouse (the same 56 mice); stars show unadjusted p. (e) Mean relative abundance of the dominant orders at baseline, 4h and 24h. (f to h) Log2 change from each mouse’s own baseline in Lachnospirales (f), Oscillospirales (g) and Bacteroidales (h); group medians with interquartile ranges (n = 19 control, 20 pain, 20 bystander at 4h; 15, 16, 16 at 24h). (i) Pain against bystander change from control (log2 difference-in-differences, MaAsLin3) for 125 genomes; dashed line, identity. Both axes subtract the same control arm and genomes are not independent, so the correlation is inflated by shared control noise. (j) Genomes with the largest bystander estimates in Lachnospirales, Oscillospirales and Bacteroidales: difference-in-differences at 4h relative to control, coefficient ± 1 standard error. (k) KEGG pathways with the lowest q in bystanders, plus the two tryptophan-related pathways: log2 change versus control with 95% confidence intervals. (l,m) Bystander minus pain estimate against the mean of the two for genomes carrying butyrate production (l; n = 38) or tryptophan biosynthesis (m; n = 48) capacity in Lachnospirales and Oscillospirales; dashed line, mean difference; grey band, mean ± 1.96 SD. Stars in b are uncorrected p (*p < 0.05, **p < 0.01, ***p < 0.001, ****p < 0.0001); stars in f to h, j and k are q (*q < 0.05, **q < 0.01). Tests, exact n, correction families and notation for every panel are in Supplementary Table S3.

We next asked which bacteria contributed to the community composition. Across all groups, Lachnospirales, Oscillospirales and Bacteroidales were the most abundant orders (Fig. 4e), and their relative abundances shifted over time (Fig. 4e). Lachnospirales (Fig. 4f) and Oscillospirales (Fig. 4g) increased in both pain and bystander groups at 4h and remained elevated at 24h, after bystander hypersensitivity had resolved. Bacteroidales decreased relative to baseline in both groups at 4h, although these changes did not differ significantly from controls (Fig. 4h). Verrucomicrobiales decreased mainly in bystanders, driven by a set of closely related Akkermansia genomes (Fig. S3e). At the level of individual microbial genomes, changes from baseline to 4h relative to controls were strongly correlated between pain and bystander mice (Fig. 4i). Several genomes within Lachnospirales and Oscillospirales, including Enterocloster clostridioformis and Lawsonibacter asaccharolyticus, increased in bystanders, with similarly directed estimates in pain mice that did not reach significance (Fig. 4j).

Given the changes in circulating metabolites following the social transfer of pain, we next examined whether the microbial response altered the potential metabolic activities of the microbiome. Microbial genes involved in fatty acid degradation, β-alanine metabolism, phenylalanine metabolism, benzoate degradation, and starch and sucrose metabolism were more abundant in bystanders relative to controls, with changes in the same direction in pain mice that did not reach significance. We detected no increase in genes involved in tryptophan metabolism in either group, whereas those involved in aromatic amino acid biosynthesis tended to be less abundant in bystanders (Fig. 4k). We then asked whether the relative abundance of microbial genomes capable of producing metabolites of interest had also changed. Nearly all genomes annotated for butyrate production (Fig. 4l) and for tryptophan biosynthesis (Fig. 4m) had positive estimates relative to controls in both groups, with slightly larger estimates in bystanders. These increases in the relative abundance of individual genomes were not accompanied by significant increases in the corresponding biosynthetic pathways across the microbial community.

Together, these findings reveal that bystanders and their partners in pain undergo parallel changes in gut microbial composition 4h after social interaction. Remarkably, shared increases in Lachnospirales and Oscillospirales persisted after behavioral pain state matching had resolved.

### Physiological state matching unfolds on distinct timescales across peripheral systems

Having identified shared responses within individual systems, we next examined the extent of correspondence across the serum metabolome, circulating immune cells, and fecal microbiome. Immediately following the interaction, changes relative to controls were strongly correlated between pain and bystander mice across serum metabolites (Fig. 5a) and immune markers at 0h (Fig. 5b). This correspondence remained evident in immune profiles at 4h (Fig. 5c) and in fecal microbial genomes at 4h (Fig. 5d). Corresponding responses were present across every system examined, including the later immune response at 4h, when changes were generally greater in pain mice.

**Figure 5.**
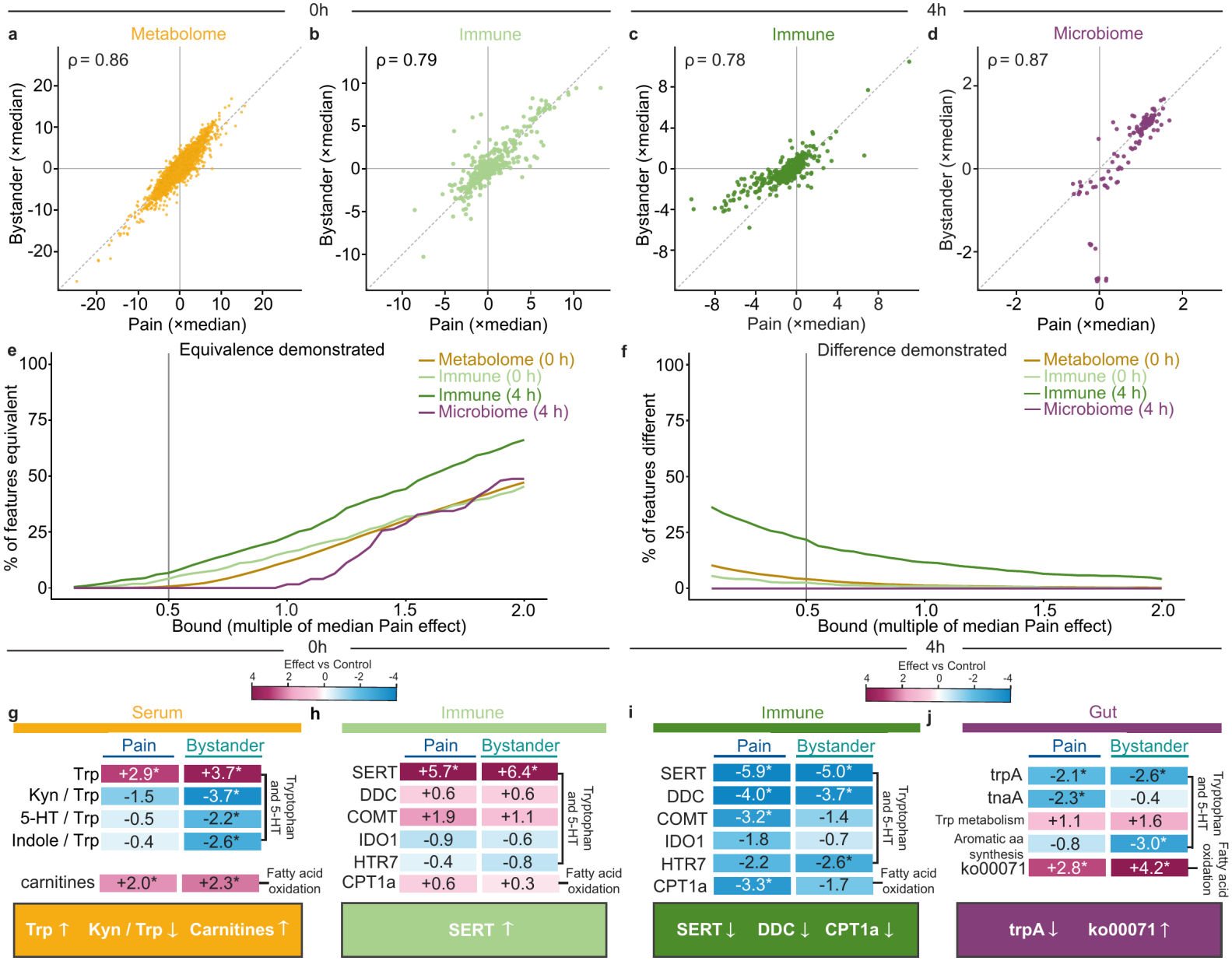
Pain and bystander responses converge across physiological systems. (a to d) Pain against bystander effect for each feature: serum metabolome at 0h (a; 6,396 features), circulating immune markers at 0h (b) and 4h (c; 432 population by marker pairs each) and fecal microbial genomes at 4h (d; 125 genomes). Axes are in units of each layer’s median absolute pain effect (×median); dashed line, identity. Both axes subtract the same control arm, so the null is not zero. (e,f) Percentage of features with equivalent (e) or different (f) pain and bystander effects across bounds expressed as a multiple of the layer’s median pain effect; the vertical line marks 0.5×, the conservative bound. (g to j) Effect versus control for pain and bystander mice on tryptophan and 5-HT measures (bracketed) and fatty acid oxidation measures, by compartment: serum at 0h (g), immune cells at 0h (h) and 4h (i) and the gut metagenome at 4h (j). Cells show the test statistic of each exposed group against control (color scale 4 to −4); * marks p < 0.05, uncorrected. Boxes below summarize the direction of change in each system. The layers come from separate cohorts, so the data do not order events across tissues. Tests, exact n, correction families and notation for every panel are in Supplementary Table S3.

To determine the extent to which individual physiological changes were comparable in magnitude, we performed two one-sided tests (TOST) of equivalence for each feature. We expressed the bound as a multiple of each layer’s median absolute pain effect, which allowed comparison across layers. A feature was equivalent when the 90% confidence interval of the difference fell entirely inside the bound (Fig. 5e). Few features met a stringent criterion for equivalence (0.5×; 0 to 7%). Few features differed from each other either (0 to 4%), except for immune features at 4h, where 22% did (Fig. 5f). Many individual comparisons therefore remained unresolved under these strict criteria, indicating that broad correspondence did not establish equivalence for every feature. At a permissive bound (2×), equivalence increased in every measured system, reaching 45 to 66% of metabolite and immune features and 49% of microbial genomes. Many features therefore changed by similar amounts in pain and bystander mice, although we did not expect identical responses across systems with such different drivers, and equivalence was not established for most features at the stringent bound. An exploratory search for specific microbe-metabolite associations with mmvec [42] found none, so the evidence for matching rests on system-level patterns, not on microbe-metabolite pairs.

Given serotonin’s role in social transfer and the shared increases in circulating carnitine-related metabolites, we examined whether related responses extended across systems. Serum tryptophan was greater in both groups, whereas ratios of kynurenine, serotonin, and an indole-related metabolite compared to tryptophan were lower in bystanders, with similarly directed estimates in pain mice (Fig. 5g). Immune-cell SERT was greater in both groups at 0h (Fig. 5h), followed by a decrease in SERT and DDC expression at 4h (Fig. 5i). Shared microbial changes included lower abundance of the tryptophan biosynthesis gene trpA (Fig. 5j). These findings identify corresponding changes in tryptophan-related metabolites, serotonin regulation, and microbial biosynthetic capacity, with distinct responses across compartments and sampling times.

Correspondence also extended to measurements related to fatty acid metabolism. Both groups showed greater circulating carnitine-related metabolites at 0h (Fig. 5g) and greater abundance of microbial genes assigned to fatty acid degradation at 4h (Fig. 5j). Immune-cell CPT1a showed no detectable change at 0h (Fig. 5h) and was lower in pain mice at 4h (Fig. 5i). The shared serum and microbial responses therefore occurred alongside a later difference in an immune-cell protein involved in fatty acid metabolism.

Together, this suggests that a one-hour social interaction is accompanied by widespread physiological correspondence between uninjured bystanders and mice in pain, encompassing shared metabolic and immune responses and corresponding changes in the fecal microbiome (Fig. 5g–j).

## Discussion

We previously showed that uninjured bystanders develop pain hypersensitivity after interacting with a familiar mouse experiencing pain [14]. Here, we found that bystanders also come to share aspects of their injured partners’ peripheral physiological state. Uninjured bystanders resembled mice in pain across all three peripheral systems examined, although the correspondence emerged on different timescales. Immediately following the social interaction, pain and bystander mice showed similar circulating metabolic and immune profiles. By 4h, immune changes were more pronounced in pain mice, likely reflecting ongoing CFA-induced inflammation. At this time point, the two groups showed parallel shifts in fecal microbiome composition at both the order and genome levels. Shared microbial changes persisted at 24h, after bystander hypersensitivity had resolved.

Bystanders and mice in pain showed similar changes in neural activity in the nucleus of the solitary tract (NTS) and nucleus ambiguus, regions involved in sensing and regulating visceral function [24, 30]. However, activity differed between social partners in several regions involved in autonomic output, including the dorsal motor nucleus of the vagus and dorsomedial hypothalamus. The increased activity in the NTS in bystanders was particularly striking. Given its role as the first central relay for visceral vagal afferents, this raises the possibility that bystanders receive sensory feedback from changes in their own peripheral physiology during the social transfer of pain. The NTS also receives descending inputs from the brain, leaving open the relative contributions of central and peripheral signals to this response.

Prior work shows that social stress alters microbial communities and circulating inflammatory signals [20]. Neural pathways also link psychological stress to intestinal inflammation and microbial composition [43, 44]. During inflammatory pain, changes in circulating metabolites and immune function are somewhat anticipated, although studies using CFA have typically examined later time points [45–47]. Here, we see that by the end of a one-hour social interaction, bystanders show serum metabolic and immune profiles that closely resemble those of their injured partners. One possibility is that neural responses to a partner in pain engage hormonal and autonomic pathways that alter peripheral physiology in the bystander. These peripheral systems also communicate with the brain and could, in turn, influence how long hypersensitivity persists after the partners are separated. Two features of our data point to specific ways in which this could occur, including changes in tryptophan availability and serotonin regulation, and changes in fatty acid metabolism.

Serum tryptophan increased in both the pain and bystander mice, and the ratio of tryptophan to large neutral amino acids (LNAAs) shifted in the direction that favors tryptophan transport into the brain [21]. We have shown that serotonin release in the nucleus accumbens drives the acquisition of socially transferred pain [17]. Increased tryptophan availability could therefore support serotonin synthesis in the brain and contribute to state matching in bystanders. However, peripheral precursor availability does not directly establish brain uptake or synthesis, and whether serotonin is increased in the brain of bystanders is unknown.

Immediately following the social interaction, serotonin transporter (SERT) expression was elevated across multiple immune cell populations, including B and T cells, in both pain and bystander mice. By 4h, SERT expression had declined in both groups. Serotonin enhances T cell activation through the 5-HT7 receptor [39], raising the possibility that changes in SERT expression alter how lymphocytes take up and respond to serotonin following the interaction. In the fecal microbiome, the relative abundance of trpA decreased in both groups, although tryptophan metabolism pathways as a whole did not change significantly. Given that gut microbes can regulate host serotonin synthesis [48], the later microbial changes could also influence serotonin regulation. Together, these findings raise the possibility that the serotonergic mechanisms underlying pain state matching extend beyond the brain. Increased phosphorylation of NF-κB in T and B cells further indicates that the early correspondence includes intracellular inflammatory signaling, as expected. Overall, we do not see the leukocyte profile expected if the response were purely inflammatory: LPS rapidly shifts leukocyte composition, increasing neutrophils and decreasing lymphocytes [49, 50], whereas composition was unchanged at 0h in pain and bystander mice and changed in only two populations in bystanders at 4h (Fig. 3e). This pattern exemplifies the capacity of the immune system to sense bodily states beyond infectious threats.

Changes related to fatty acid metabolism were also evident across physiological systems. Immediately following the social interaction, both groups showed increased circulating acylcarnitines alongside N-acyl amides, including GABA- and glutamate-containing conjugates. In mice, β-adrenergic stimulation can increase circulating acylcarnitines [51], raising the possibility that neural responses to a partner in pain engage sympathetic pathways that mobilize fatty acids in the bystander. However, the reduced labeling in the dorsomedial hypothalamus and raphe pallidus in bystanders leaves open which pathways contribute to this response. Some acylcarnitines can also activate inflammatory signaling pathways [38] and could therefore influence immune responses following the interaction. In the fecal microbiome, microbial genes involved in fatty acid degradation and genomes annotated for butyrate production showed similar increases in relative abundance in both groups. In circulating immune cells, expression of CPT1a, which facilitates mitochondrial fatty acid oxidation [52], was unchanged at 0h and declined at 4h only in pain mice. Whether the early rise in circulating acylcarnitines contributes to immune signaling or helps sustain bystander hypersensitivity remains an open question.

Circulating corticosterone was elevated in both pain and bystander mice immediately after the interaction, indicating activation of the HPA axis, which may contribute to the state matching in pain and bystander mice. However, the effects of stress on pain sensitivity are not uniform, and can produce hyperalgesia or analgesia [53]. Further, following acute restraint stress, rats actually show decreases in tryptophan, which is in opposition to the shift we see in pain and bystander mice [54]. Thus, the metabolic response shared by social partners overlaps only in part with these acute stress profiles. We previously found that inhibition of glucocorticoid synthesis after acquisition has no impact on bystander hypersensitivity [14]. This finding argues against a requirement for sustained corticosterone elevation to maintain socially transferred pain, while leaving open the possibility that an early stress response to a partner in pain contributes to its acquisition.

## Limitations of the study

We measured metabolic, immune, and microbial responses in different cohorts, and no animal contributed samples across all three systems. Because blood collection can itself alter corticosterone and behavior, we collected blood terminally in separate cohorts to avoid the effects of repeated sampling [55]. Neural activity was also captured over a period encompassing a 4h social interaction, whereas the earliest serum and immune measurements followed a one-hour interaction. We therefore could not determine the relative timing of these responses or whether an early metabolic response in an individual bystander predicted its later immune or microbial response. Our exploratory mmvec analysis did not identify clear microbe–metabolite associations [42], although the limited number of matched samples reduced our power to detect such relationships.

Shared microbial changes could also reflect home-cage effects or microbial exchange between partners. Control mice were housed together, whereas pain and bystander mice were balanced within cages. Consequently, comparisons with controls may be influenced by differences between home cages. Although microbial exchange could contribute to the shared response, we observed little coprophagy during the interaction and separated the partners afterward. Finally, all experiments used male mice for comparison with our previous work [16, 17]. Males and females can engage different mechanisms of pain processing [56, 57], and sex influences how social context modulates pain and empathy-related behavior [58]. Whether physiological state matching differs between males and females remains unknown.

A central question is whether the neural responses to a partner’s pain initiate these peripheral changes, and whether signals from the body help sustain hypersensitivity after the social partners are separated, in particular how they are integrated in the peripheral-sensing and peripheral-responding brain regions identified in this work. More broadly, these findings suggest that state matching extends to shared physiology across metabolic, immune, and microbial systems. The time course reveals that some physiological effects of a partner’s pain persist beyond the pain behavior, with implications for health.

## Acknowledgments

We thank Marvic Carrillo Terrazas and Ileana Villamil for their support of this work. This material is based upon work supported by the National Science Foundation Graduate Research Fellowship Program for C.B. (DGE-2545911). Any opinions, findings, and conclusions or recommendations expressed in this material are those of the author(s) and do not necessarily reflect the views of the National Science Foundation. This work was also supported by NIH R00 HD105016, R01 HD121701 (I.S.) and R01 HD120567 (I.S. and S.V.D.). G.U. acknowledges support from the Howard Hughes Medical Institute (GT17584), the NIDDK-funded San Diego Digestive Diseases Research Center (P30 DK120515), the NIH Common Fund’s Faculty Institutional Recruitment for Sustainable Transformation (FIRST) program (NCI U54CA272220), and the NCCIH (R21AT013617). J.A.G. was funded by the Shaffer Family Foundation. M.L.S acknowledges support from endowed funds and a seed grant from the T. Denny Sanford Institute for Empathy and Compassion (TDSEIC 2049175), the Sloan Foundation (FG-2024-22111), the Whitehall Foundation (2022-08-15), the Kavli Institute for Brain and Mind (2054533). This work was also supported by a fellowship from the T. Denny Sanford Institute for Empathy and Compassion for N.K. (2048655), and a fellowship from the W.M. Keck Foundation for P.R.B (1001942-SP-Peel-Asa). L.A.B. is supported by the Reproductive Scientist Development Program (NIH K12HD000849) and the FIRST Program (NIH U54CA272220). During the preparation of this work, the authors used Claude (Anthropic; Sonnet 5.5) to assist with editing and running analysis code, improving the grammar and clarity of the text, and arranging figure layouts. The authors reviewed and edited all output and take full responsibility for the content of the publication.

## Author contributions

Conceptualization: K.O. (Fig. 1, Fig. 5, Supplement); L.B. (Fig. 2, Supplement); I.S. (Fig. 3); G.U. (Fig. 4); J.G. (Fig. 4, Supplement); M.L.S (Fig. 1, Fig. 2, Fig. 3, Fig. 4, Supplement).

Experimental design: K.O. (Fig. 1, Fig. 5); J.Zh. (Fig. 2, Fig. 4); P.R.B. (Fig. 1, Fig. 2, Fig. 3, Fig. 4); S.V.D. (Fig. 3); J.Ze. (Fig. 2); S.T. (Fig. 1); L.B. (Fig. 2); I.S. (Fig. 3); G.U. (Fig. 4); J.G. (Fig. 4, Supplement); M.L.S (Fig. 1, Fig. 2, Fig. 3, Fig. 4, Supplement).

Investigation (behavior): K.O. (Fig. 1, Fig. 5, Supplement); J.Zh. (Fig. 1, Fig. 2, Fig. 4, Fig. 5, Supplement); P.R.B. (Fig. 1, Fig. 2, Fig. 3, Fig. 4, Fig. 5); N.K. (Fig. 1); S.T. (Fig. 1); D.M.F. (Fig. 2); J.G. (Supplement).

Investigation (tissue processing and omics): K.O. (Fig. 1, Fig. 5); J.Zh. (Fig. 1, Fig. 2, Fig. 4, Fig. 5); P.R.B. (Fig. 1, Fig. 2, Fig. 3, Fig. 4); S.V.D. (Fig. 2, Fig. 3, Fig. 4, Supplement); J.Ze. (Fig. 2); N.K. (Fig. 1); D.M.F. (Fig. 2); L.B. (Fig. 2); I.S. (Fig. 2, Fig. 3, Supplement); G.U. (Fig. 4).

Formal analysis: K.O. (Fig. 4, Fig. 5, Supplement); J.Zh. (Fig. 1, Fig. 4); P.R.B. (Fig. 1); S.V.D. (Fig. 3, Supplement); J.Ze. (Fig. 2); N.K. (Fig. 1); C.B. (Fig. 4); D.M.F. (Fig. 4); H.H. (Fig. 4); L.B. (Fig. 2); I.S. (Fig. 3, Supplement); G.U. (Fig. 4); J.G. (Fig. 4); M.L.S (Fig. 1, Fig. 2, Fig. 3, Fig. 4).

Data visualization: K.O. (Fig. 1, Fig. 2, Fig. 3, Fig. 4, Fig. 5, Supplement); J.Zh. (Fig. 1); P.R.B. (Fig. 1); S.V.D. (Fig. 3, Supplement); C.B. (Fig. 4); H.H. (Fig. 4); L.B. (Fig. 2); I.S. (Fig. 3, Supplement); G.U. (Fig. 4); J.G. (Fig. 4); M.L.S (Fig. 1, Fig. 2, Fig. 3, Fig. 4).

Writing, original draft: K.O.; J.Zh.; S.V.D.; J.Ze.; N.K.; L.B.; I.S.; G.U.; J.G.; M.L.S.

Writing, review and editing: K.O.; J.Zh.; P.R.B.; S.V.D.; C.B.; I.S.; G.U.; J.G.; M.L.S.

Resources: L.B.; I.S.; G.U.; J.G.; M.L.S.

Supervision and project administration: K.O.; J.Zh.; L.B.; I.S.; G.U.; J.G.; M.L.S.

Funding acquisition: L.B.; G.U.; J.G.; M.L.S.

Animal protocol approval: K.O.; G.U.; M.L.S.

## Competing interests

Authors report no competing interests.

## Materials and Methods

### Animals, drugs and behavior

#### Animals

All animal procedures were in accordance with National Institutes of Health guidelines, and animal protocols were approved by the Institutional Animal Care and Use Committee at the University of California, San Diego. All mice were housed in groups of two or four per cage in a temperature-controlled room (∼22 °C) within a 12-hour reverse light/dark cycle (light off 7:00-19:00) with food and water ad libitum, on a ventilated rack (Innovive). 8-12 week old male C57BL/6J mice were used for all experiments except the brain activity mapping (Jackson Laboratory, strain #000664), and were allowed >7 days to acclimate to the colony prior to experiments. For TRAP experiments, TRAP mice (Fos2A-iCreER) were originally developed by the Luo Laboratory [59] and generously provided by the Malenka Laboratory and crossed with Ai14-TdTomato Cre-reporter mice (B6.Cg-Gt(ROSA)26Sor^tm14(CAG-tdTomato)Hze/J, strain #007914 Jackson Laboratory) to visualize active neurons. A total of 139 mice were included in the analyses across four experiments: neural activity mapping (Fig. 1, n = 11), serum metabolomics (Fig. 2, n = 24), mass cytometry (Fig. 3, n = 48, 24 per time point), and fecal metagenomics (Fig. 4, n = 56).

#### Drugs

Complete Freund’s adjuvant (CFA; Cat#F5881, Sigma-Aldrich) was injected into the plantar surface of the left hind paw (15 µL). 4-Hydroxytamoxifen (4-OHT; ≥70% Z-isomer; Cat#HB6040, Hello Bio) was dissolved in ethanol at 20 mg/mL, combined with a 1:4 (v/v) mixture of castor oil (Cat#L04224, Alfa Aesar/Thermo Fisher Scientific) and sunflower seed oil (Cat#S5007, Sigma-Aldrich) to a final concentration of 20 mg/mL, and the ethanol was removed by vacuum centrifugation. 4-OHT was administered intraperitoneally at 50 mg/kg.

#### Social transfer of pain

##### Behavioral paradigm

We used our standard social transfer of pain paradigm, for which we have published a detailed protocol [16, 17]. Briefly, mice were acclimated to the behavioral testing room and von Frey rack for two consecutive days prior to the social interaction day. Baseline mechanical withdrawal thresholds were measured the day before social interaction. Cagemates were assigned as control + control pairs or pain + bystander pairs. On the test day, after a >30 min acclimation to the room, pain mice were injected with CFA and immediately paired with a bystander and placed into clean empty cages (Innocage M-BTM bottom with MVX1 lid; Innovive) with ALPHA-dri bedding (Shepherd Specialty Papers), without food or water, for a 1-hour social interaction. Control mice were tested in a separate room. Mechanical sensitivity testing (von Frey, Up-Down [60]) and stool collection occurred at 0h, 4h and 24h after the social interaction. Mice were subsequently housed in pairs with treatment-matched cagemates. In a separate cohort, animals were recorded during the one-hour social interaction to score coprophagy.

#### Targeted recombination in active populations (TRAP)

TRAP2 mice experienced a modified social transfer of pain paradigm that differed in the following ways: After acclimation to the room on the testing day all mice received 4-OHT and socially interacted with their partner for 4h due to the fact that the TRAP labeling window spans several hours. Seven to 12 days after the social interaction, TRAP2;Ai14 mice were perfused, and brains were sectioned and imaged to quantify regional counts of tdTomato-expressing neurons.

#### Behavioral scoring

Coprophagy behavior in bouts was scored manually for each pair of subjects using ELAN (EUDICO Linguistic Annotator) software. A bout was scored from the start to the end of a consumption event; only the number of bouts was analyzed, not their duration. All scorers were blind to the treatment conditions.

#### Histology, imaging and cell quantification

Mice were anesthetized with isoflurane and transcardially perfused with 1× phosphate-buffered saline (PBS; Cat#76371-734, VWR) followed by 4% paraformaldehyde (PFA; Cat#158127, Sigma-Aldrich) in PBS. Brains were removed, postfixed in 4% paraformaldehyde for 24 hours and stored in PBS with 0.03% sodium azide until further processing. Before slicing, brains were transferred into 30% sucrose, embedded in OCT (Tissue Plus O.C.T. Compound; Cat#4585, Fisher HealthCare), and sectioned coronally at 40 µm on a cryostat, with every fourth section mounted. Sections were washed with DAPI (Cat#D1306, Invitrogen) at 1:25,000, mounted onto single-frosted microscope slides (Cat#7105, Pearl; Cat#29-101, Genesee Scientific) in anterior-to-posterior order, and coverslipped with Fluoromount-G mounting medium (Cat#00-4958-02, Invitrogen) under No. 1.5 cover glass (Cat#12541037, Fisherbrand). Imaging was performed on an Olympus VS200 slide scanner with a 20x objective, using a single set of acquisition settings applied to every brain. Regional counts were obtained with the QUINT workflow [61]. DAPI and tdTomato images were exported at 2.5 µm/pixel with a fixed display range for all brains. Sections were registered to the Allen Mouse Brain Common Coordinate Framework (CCFv3, 2017; [62]) with DeepSlice [63], QuickNII [64] and VisuAlign; olfactory bulb sections were positioned manually and damaged sections were excluded. tdTomato-positive cells were segmented in ilastik [65] with a pixel classifier applied unchanged to all brains, segmentation masks were converted to Glasbey-indexed images in Fiji [66] using a custom macro, and Nutil [67] was used to count cells within each region of interest. Density (cells/mm2) for each region was calculated as total cells divided by total region area. For the regional analysis, each region’s object density was normalized to the mean density across five reference regions that did not respond to either manipulation (ectorhinal area, dentate gyrus, dorsal lateral geniculate nucleus, caudoputamen and superior colliculus sensory layers), and fourteen nodes of central autonomic control were examined, grouped by function. Group effects were expressed as the difference from control in normalized density and as pooled fold change across the two exposed groups. Group effects were tested with planned pairwise contrasts (control vs pain, control vs bystander, and pain vs bystander) against a pooled within-group error term, with p values uncorrected across the fourteen nodes. Pain and bystander mice were also combined into a single exposed group (n = 7) and compared with controls (n = 4) by two-sample t-test, and the ratio of means is reported with the 95% confidence interval on the difference expressed as a ratio. Under Benjamini-Hochberg correction [68] across all 42 contrasts, only the pain versus bystander comparison in the dorsomedial hypothalamus (p = 0.0007) had q < 0.05; the contrasts are reported in Supplementary Table S1. The unit of analysis was the mouse.

#### Statistics (behavior and histology)

The test, exact n, correction family and significance notation for every figure panel are listed in Supplementary Table S3; unless stated otherwise, n is the number of mice. All statistical analyses of behavior and histology were performed in GraphPad Prism 11. Time-course measurements were analyzed by two-way repeated-measures ANOVA with time and group as factors; where animals were missing one or more time points, a mixed-effects model was used in place of repeated-measures ANOVA. Single time point comparisons across more than two groups were analyzed by one-way ANOVA, and comparisons between two groups by two-tailed unpaired t tests. All post hoc multiple comparisons used the Holm-Šídák correction. For repeated-measures and mixed-effects analyses, groups were compared with their respective control at each time point. All data are presented as mean ± SEM unless stated otherwise.

### Blood processing and mass cytometry

#### Collection and preservation of peripheral whole blood

Sodium heparin was recovered from BD Vacutainer sodium heparin tubes (Becton, Dickinson and Company) by rinsing the tube interior with 200 µL of filtered PBS. Mice were bled retro-orbitally using heparinized capillary tubes into 10 µL of the recovered heparin solution. Whole blood was fixed with Proteomic Stabilizer (Smarttube, Inc.) at a 1.4:1 stabilizer-to-blood volume ratio, incubated for 10 minutes at room temperature, and frozen at −80 °C in cryotubes until further processing.

#### Red blood cell lysis

Thaw-Lyse Buffer concentrate (Smarttube, Inc.) was diluted in MilliQ ddH2O to generate a fresh 1X solution before each red blood cell lysis. Cell staining media (CSM) was prepared by adding 10 g bovine serum albumin (BSA) and 0.4 g sodium azide (NaN3) to 2 L of 1X PBS, mixing thoroughly, and filtering using a 0.2 µm bottle-top filter; stored at 4 °C until use. Frozen, fixed peripheral blood was thawed on ice for 10 minutes, then at room temperature for ∼10-20 minutes until completely thawed. Thawed blood samples were added to 40 mL of 1X Thaw-Lyse Buffer, mixed, and incubated for 10-20 minutes at room temperature, depending on the extent of over-fixation. Cells were pelleted at 600 × g for 5 minutes at room temperature, the supernatant was aspirated, and the cells were resuspended in a further 40 mL of 1X Thaw-Lyse Buffer and incubated for 5-15 minutes at room temperature. After centrifugation at 600 × g for 5 minutes, the supernatant was aspirated, and the cell pellets were washed in 5 mL of CSM, centrifuged at 600 × g for 5 minutes, and resuspended in 1 mL of CSM for barcoding.

#### Antibody panel

A 46-plex mass cytometry antibody panel was constructed for phenotyping of immune cell subsets and detection of intracellular signaling protein phosphorylation, immune function and metabolism, and monoamine machinery (Supplementary Table S2). Antibodies were purchased as purified, carrier-free (no bovine serum albumin, no gelatin) formats, which were then conjugated in-house with trivalent metal isotopes utilizing the MaxPAR antibody conjugation kit per manufacturer’s instructions (Standard Biotools Inc.). All antibodies used in the analysis were titrated and validated on samples that were processed identically to the samples used in this study.

#### Barcoding and antibody staining

Samples were barcoded as previously described [69]. Briefly, cells were transiently permeabilized with saponin and barcoded with a combination of palladium metal isotopes (102Pd, 104-106Pd, 108Pd, 110Pd), following a 3-out-of-6 scheme, allowing up to 20 samples to be pooled per plate. Then, after incubation with anti-mouse Fc block (BioLegend), pooled barcoded cells were stained with surface antibodies for 30 min at room temperature with gentle agitation (600 rpm). For intracellular antibody staining, cells were then permeabilized for 10 min at 4 °C with methanol and then stained with intracellular antibodies for 30 min at room temperature with gentle agitation (600 rpm). Pools of barcoded and antibody-stained samples were analyzed on the mass cytometer instrument (XTi Mass Cytometer, Standard Biotools Inc.). For each cohort, the 24 samples were evenly distributed across two barcoding plates, with corresponding staining tubes, to ensure balanced representation of each group and minimize batch effects during sample acquisition. To control for signal amplification shifts during the runs, normalization beads (Standard Biotools, Inc.) were added to each pooled sample upon acquisition. The mass cytometry data from all pooled samples was normalized using the premessa pipeline (version 0.3.4, https://github.com/ParkerICI/premessa), based on [70].

#### Processing of mass cytometry data

Files were de-barcoded using the premessa pipeline’s debarcoding tool (version 0.3.4, https://github.com/ParkerICI/premessa), based on [71]. Manual, supervised gating was performed using CellEngine (CellCarta, Canada) [RRID: SCR_022484], clustering immune cell populations according to conventional surface marker composition. Within singlet, live CD45+ cells, immune cell populations were identified by manual gating (Supplementary Fig. S2), yielding 22 populations for analysis. Major lineages were defined as follows: granulocytes (Ly6G+), B cells (CD19+CD3−), CD4+ T cells (CD3+CD4+), CD8+ T cells (CD3+CD8a+), γδ T cells (CD3+CD4−CD8a−TCRγδ+), NK cells (CD19−CD3−NK1.1+), monocytes (NK1.1−CD11b+F4/80lo), macrophages (CD11b+F4/80hi), and dendritic cells (CD11b−CD11c+). Within these lineages, we further identified naive (CD44loCD62L+), effector memory (CD44+CD62L−), and central memory (CD44+CD62L+) subsets of CD4+ and CD8+ T cells; regulatory T cells (CD4+FoxP3+CD25+); T helper 1 (Th1; CD4+T-bet+), Th2 (CD4+CRTH2+), and Th17 (CD4+IL-23R+) cells; and monocyte subsets, namely non-classical (Ly6C−), intermediate (Ly6Clo), and classical (Ly6Chi) monocytes. Population frequencies among all CD45+ cells and median signal intensities of functional markers (Supplementary Table XYZ) were exported. Median signal intensities underwent asinh transformation with a cofactor of 5. For visualization, gated events from 1 sample each from the control, pain, and bystander groups at 0h were exported and embedded in two dimensions by UMAP [72] using the uwot package [DOI: 10.32614/CRAN.package.uwot] in R [R Core Team, https://www.R-project.org/] on asinh-transformed expression of Ly6G, CD19, CD3, CD4, CD8a, TCRgd, NK1.1, CD11b, F4/80, and CD11c (n_neighbors = 20, min_dist = 0.1, 200 epochs, seed = 42). Cells are colored by their manually gated population.

#### Statistical analyses (mass cytometry)

Cell population frequencies among all CD45+ cells and median signal intensities of functional markers were analyzed at each time point with linear mixed-effect models including group as a fixed effect and cage as a random effect (data ∼ group + (1 | cage)) using the lme4 package [73] in R [R Core Team, https://www.R-project.org/]. Degrees of freedom were estimated by the Satterthwaite approximation [74, 75], and the p value for each group contrast was taken from the model. Cage was the random-effect grouping because exposed mice were housed in mixed pain-bystander cages. P values were corrected for multiple comparisons within each time point using the Benjamini-Hochberg procedure (432 population by marker pairs by three contrasts for marker medians; 22 populations by three contrasts, or 66 tests, for population frequencies); *FDR < 0.05, **FDR < 0.01, ***FDR < 0.001 where q values are shown. Stars beside the forest plots (Fig. 3l,m) and above the box plots (Fig. 3p to w) give nominal p values for pain versus control and bystander versus control, without correction. Corrected q values determine the stars in Fig. 3e, the dark points in Fig. 3f to k, the heat map in Fig. 3l,m (bystander versus pain), and the filled symbols in Fig. 3l,m (q < 0.05). Concordance between bystander and pain responses was assessed on the per-pair effects versus control (the 132 highlighted pairs shown in Fig. 3n,o and all 432 pairs at each time point). Because both axes are estimates with sampling error, slopes were fit by Deming regression [76], with the error-variance ratio set to the ratio of the mean squared standard errors of the bystander and pain estimates, and agreement was summarized with Lin’s concordance correlation coefficient [77] and Pearson correlation. Slope confidence intervals were obtained by a cluster bootstrap that resampled whole populations (2,000 resamples), because pairs sharing a population are not independent.

### Serum and stool metabolomics

#### Serum and plasma extraction

Serum and plasma samples were processed using the Phree™ 96-well phospholipid removal kit (Phenomenex Inc., Torrance, CA, USA). Samples (50 µL) were pipetted onto the center of the filter membrane in each well, and 400 µL of 100% methanol was added to each well to precipitate proteins. Plates were centrifuged at 500 × g for 5 min, and the filtrates were collected and dried in a CentriVap Benchtop Vacuum Concentrator (Labconco, Kansas City, MO, USA). Dried plates were covered and stored at −80 °C until LC-MS/MS analysis. Prior to analysis, samples were resuspended in 100 µL of 50% (v/v) methanol in water containing 1 µM sulfadimethoxine as internal standard, sonicated for 10 min, and centrifuged at 500 × g for 10 min to remove remaining particulates before transfer to a shallow-well plate.

#### Stool extraction

Fresh fecal pellets were collected, held on dry ice, weighed and stored at −80 °C until processing. Whole pellets were resuspended in 1 mL PBS and mechanically disaggregated with an inoculating loop, as previously described [78] and were extracted with 800 µL of ice-cold 50:50 (v/v) methanol:water (LC-MS grade). Samples were mixed by pipetting 20 times and incubated at 4 °C for 30 min to precipitate proteins, then centrifuged at >15,000 × g for 10 min. Supernatants were transferred to a new 96-well plate, taking care to avoid the pellet, and dried in a CentriVap Benchtop Vacuum Concentrator (Labconco). Dried extracts were stored at −80 °C until analysis. Prior to LC-MS, samples were resuspended in 200 µL of 50:50 (v/v) methanol:water containing 1 µM sulfadimethoxine as internal standard.

#### LC-MS/MS analysis

Untargeted metabolomics for all sample types was performed on a Vanquish UHPLC system coupled to a Q Exactive mass spectrometer (Thermo Fisher Scientific, Waltham, MA, USA). Chromatographic separation was achieved on a Kinetex Polar C18 column (100 × 2.1 mm, 2.6 µm, 100 Å; Phenomenex) at a flow rate of 0.5 mL/min. Mobile phase A was water and mobile phase B was acetonitrile, both LC-MS grade and containing 0.1% formic acid (Optima LC-MS, Fisher Scientific). The gradient began at 5% B, held for 1 min, increased to 100% B over 7 min, and held for 0.5 min before returning to initial conditions. Data were acquired in positive ion mode using data-dependent acquisition, in which each full MS scan was followed by MS/MS of the five most abundant ions.

#### Metabolomics data analysis

##### Feature detection and annotation

Raw files were deposited at MassIVE (MSV000101572) and processed through the GNPS2 Everything Bagel workflow [79] (task d7ac120296754a2a8ae32bd7513695f2). Feature finding across the 24 serum samples produced 41,894 aligned features. Features were annotated by spectral library matching in GNPS2 [80] at a cosine similarity of at least 0.7. Matches returned as “Conjugate of” or “Suspect related to” were treated as inferred rather than confirmed and were excluded from all figures. Fifty-two annotated metabolites met these criteria and were grouped into eight classes: 22 acylcarnitines, nine N-acyl amides, five amino acids, five di- and tripeptides, four tryptophan-pathway metabolites, four biogenic amines, two purines and corticosterone.

###### Preprocessing

Peak areas of zero were treated as missing rather than as measured zeros. A feature was retained if it was detected in at least half the animals of at least one group (four or more non-zero values at n = 8); 9,011 of 41,894 features passed. Retained intensities were log2 transformed and centered by subtracting the mean of the detected features within each sample (a robust centered log-ratio [81]), which removes per-sample loading differences without imputing missing values. All downstream analyses used this matrix.

###### Multivariate structure

Principal component analysis used the 4,406 features detected in all 24 animals, so that no value was imputed. Group separation was tested by permutational multivariate analysis of variance (PERMANOVA) [82, 83] on the Euclidean distance matrix of the same features, with 9,999 free permutations of the group labels (F = 4.19, R2 = 0.285, p = 0.0001). Pairwise PERMANOVA used the same procedure restricted to two groups at a time.

###### Differential abundance

Each feature was modeled on the centered log2 values as y ∼ group + (1 | cage), with cage as a random intercept (REML, lme4 in R), using the 6,396 features with at least four non-zero values in every group. Three contrasts were tested: pain versus control, bystander versus control and bystander versus pain. P values came from Wald z tests and were adjusted by the Benjamini-Hochberg procedure within each contrast, and features with q < 0.05 were considered significant. This gave 838 features for pain versus control (337 lower and 501 higher), 1,288 for bystander versus control (521 lower and 767 higher) and 13 for bystander versus pain (11 higher in bystander mice). Wald z statistics from six clusters are anti-conservative, so the contrasts were repeated with Satterthwaite degrees of freedom (lmerTest [74, 75]), which gave 281, 606 and 0 features. The cage variance was estimated at zero (a singular fit) for 3,103 of 6,396 features (48.5%). Pain versus bystander was also tested within cage: centering each feature by cage and then applying Welch’s test gave 4 features at q < 0.05, and PERMANOVA with labels permuted within cage gave p = 0.40, so no feature robustly differs between pain and bystander mice. Because exposure was assigned to whole cages (two control and four exposed), a cage-level permutation test cannot give p below 1/15 = 0.067 for control versus exposed, and cage-level inference for that contrast cannot reach conventional significance.

###### Overlap between contrasts

Features reaching Benjamini-Hochberg q < 0.10 in each control comparison under the cage model (Wald z) were intersected: 1,119 of 6,396 tested features for pain versus control and 1,678 for bystander versus control, giving 180 unique to pain, 939 shared and 739 unique to bystander. Direction of effect was compared for every shared feature as the sign of the estimate in each contrast, and all shared features changed in the same direction, as did all 701 shared at q < 0.05. Effect sizes in the two contrasts were highly correlated among the 939 shared features (Pearson r = 0.983; ordinary least-squares slope of the bystander on the pain effect 1.12) and across all 6,396 features (r = 0.915; slope 1.06).

###### Annotated metabolites

For each of the 52 annotated metabolites, the effect was the difference in mean centered log2 abundance between the exposed group and control, estimated with the same cage random-intercept model. Error bars are 95% percentile bootstrap confidence intervals of the group mean difference from 4,000 resamples of mice within each group; they do not model cage. Single annotated features were compared between each exposed group and control, and between the two exposed groups, with the same model on the same centered log2 values, without further adjustment. Asterisks mark uncorrected cage-model Wald z p values on a four-tier scale: p < 0.05 (one asterisk), p < 0.01 (two), p < 0.001 (three) and p < 0.0001 (four). Where a panel reports Benjamini-Hochberg q values instead, the threshold is given on the panel. The PERMANOVA p value cannot fall below 1 × 10−4 with 9,999 permutations, so it is reported as p = 0.0001. Glu C3:0 was detected in seven of eight control animals and eight of eight in each exposed group; all other metabolites were detected in eight animals per group.

###### Tryptophan to large neutral amino acid ratio

Tryptophan and four competing LNAAs (valine, methionine, phenylalanine and isoleucine) were taken from the library search results by compound name, keeping the highest-cosine match for each name. The competitor pool was the per-animal arithmetic mean of the four competitor centered log2 abundances. Leucine and tyrosine, also LAT1 substrates, were not confidently identified in this library and are absent from the pool, so the competitor set is limited to the four confidently identified compounds. The ratio was calculated as tryptophan minus the competitor mean, which on the log2 scale is the log2 ratio of tryptophan to the mean competitor abundance, and groups were compared on the ratio with the cage random-intercept model (Wald z). The relationship between tryptophan and the competitor pool across all 24 animals was fitted as tryptophan ∼ competitor pool + group + (1 | cage) by REML, with control as reference. The pool slope was 0.80 log2 tryptophan per log2 competitor pool (Satterthwaite p = 4.8 × 10−4). Group was tested on the intercept: pain +0.77 (Wald z p = 4.8 × 10−7; Satterthwaite p = 0.0019) and bystander +0.86 (Wald z p = 1.8 × 10−8; Satterthwaite p = 0.0010). The joint effect of group was tested by likelihood ratio on maximum-likelihood fits (χ2 = 15.0, 2 degrees of freedom, p = 5.5 × 10−4). Cage variance was 0.009 and residual variance 0.054.

###### Pathway enrichment

Pathway-level analysis was run in MetaboAnalyst [84] using mummichog [85] and GSEA against both KEGG (mmu) and BioCyc, with positive-mode input at 5 ppm mass tolerance and retention time in seconds. No pathway survived multiple-comparison correction in any contrast, and no pathway replicated across the two libraries. Tryptophan metabolism did not enrich despite 23 hits.

### Metagenomics

#### Metagenomic library preparation

Metagenomic sequencing libraries were prepared as previously described [78] using a scaled-down Tn5 tagmentation-based Nextera protocol with 2 ng of gDNA as input [86]. Libraries were sequenced at the UC San Diego Institute for Genomic Medicine Genomics Center on an Illumina NovaSeq X Plus platform (2 x 150 bp) following the manufacturer’s instructions.

#### Metagenomic processing

Paired-end FASTQ files were processed with a custom Snakemake workflow [87] for read quality control and host depletion before profiling with Woltka. Reads were quality-filtered and adapter-trimmed with fastp (v1.01) [88] and aligned to the mouse reference genome (GRCm39) with minimap2 [89] for host depletion using qp-fastp-minimap2 2023.12. The resulting host-depleted reads were profiled on the Qiita metagenomics platform [90] with the standard Woltka workflow (Woltka v0.1.7) [91] against the Web of Life reference (WoLr2) [92], yielding per-genome counts as well as KEGG ortholog (KO) and pathway counts.

#### Microbiome analysis and characterization

Genome count tables were analyzed in R (v4.5.1). Genomes were retained if they accounted for at least 0.01% of a sample’s reads in at least 5% of samples, leaving 125 genomes, and relative abundances were computed over the retained genomes. For each mouse, the change in each genome between baseline and 4h was expressed as log2[(abundance at 4h + 0.001%) / (abundance at baseline + 0.001%)], where the pseudocount corresponds to approximately a single read at the minimum depth of 100,000 reads. Mice with fewer than 100,000 reads in either sample were excluded to avoid inflated log2 ratios from undetected taxa. These per-mouse shift vectors were ordinated by principal coordinates analysis (PCoA) of their Euclidean distances using the ape package (v5.8-1) [93], and differences between groups were tested by PERMANOVA (adonis2, vegan v2.7-6, 9,999 permutations) with cohort as a permutation stratum [82, 83]. Genome-level responses were modeled with MaAsLin3 (v1.1.2) [94, 95] as a difference-in-differences design, abundance ∼ Group × Time point + (1 | Cohort) + (1 | Mouse), on total-sum-scaled, log-transformed counts. Separate models were fit for each pair of groups (bystander vs control, CFA vs control, and CFA vs bystander), and the Group × Time point coefficient estimates the difference in baseline-to-4h change between the two groups. For order-level trajectories, relative abundances were summed within each order and each mouse’s log2 change from its own baseline was compared between each exposed group and control at each post-baseline time point by a linear mixed model (log2 change ∼ group + (1 | cohort)), with Benjamini-Hochberg correction across the 12 tests shown. Change from baseline within each group was tested against zero by Wilcoxon signed-rank test.

Alpha diversity was calculated per sample from the unfiltered genome count table for samples with at least 100,000 reads. Richness was the number of distinct genomes detected, estimated by rarefaction (vegan::rarefy [83]) to the depth of the shallowest retained sample (339,962 reads) so that sequencing depth did not drive the value. Shannon diversity was the natural-log Shannon index (vegan::diversity) computed on the raw counts. Both metrics are reported as the change from each mouse’s own baseline (Supplementary Fig. S3b,c), and each group was compared with control at 4h and 24h with Benjamini-Hochberg correction across comparisons.

#### Metabolic pathway and KO analysis

KO and pathway tables were normalized separately for each sequencing run, and mice with fewer than 100,000 functional hits in either sample were excluded. Pathways were retained if they were present in all runs, were detected in at least 25% of samples within each run, and had a mean relative abundance of at least 0.001%. Per-mouse baseline-to-4h log2 fold changes in pathway abundance were compared between each pair of groups by linear models with cohort as a fixed effect. To test whether baseline community composition predicted the behavioral response, the change in each bystander’s mechanical threshold was expressed as dVF = log2(von Frey threshold at 0h / baseline threshold). Baseline genome and pathway abundances were tested for association with dVF using MaAsLin3 (abundance ∼ dVF + (1 | Cohort)) and Spearman correlation.

##### Functional capacity of genomes

Capacity for tryptophan biosynthesis, tryptophan degradation to indole (tnaA), butyrate production and GABA synthesis was annotated per genome from KEGG orthologs (KOs) assigned to predicted genes. Copies per genome were counted for K01657, K00766, K01817, K01696 and K01695 (tryptophan biosynthesis; mean copies across the five KOs), K01667 (tnaA), K00929 and K01034 (butyrate production; summed) and K01580 (glutamate decarboxylase; GABA synthesis). Genes were counted for presence only, so these annotations indicate genomic capacity and not abundance or activity. The gene-to-KO table was derived from the metagenomic analysis performed for this study.

##### Concordance of bystander and pain responses

The relationship between the bystander and pain difference-in-differences coefficients across the 125 genomes was summarized by Spearman correlation. Because control mice contribute to both contrasts, the standard p value is not valid; significance was assessed by permuting group labels within cohort (2,000 permutations) and recomputing the correlation. For the cross-layer correlations in Fig. 5b and 5c, group labels were permuted across mice without restriction by cage (5,000 permutations); for the serum correlation, labels were permuted within the constraints of the cage structure (19,440 arrangements).

##### Equivalence testing

To ask whether bystander responses matched pain responses in magnitude, each feature was tested for equivalence between bystander and pain mice by two one-sided tests (TOST) [96] using a normal approximation to the estimate and its standard error. The equivalence bound for each feature was δ = k × the median absolute pain effect (pain versus control) within that feature’s layer (metabolites, immune populations or microbial genomes), with k = 0.5 as the stringent, conservative bound shown in Fig. 5e,f, and k = 1 and k = 2 (permissive) as sensitivity bounds. A feature was called equivalent when the 90% confidence interval for the bystander-minus-pain difference fell entirely within ±δ, and different when it fell entirely outside. Features meeting neither criterion were inconclusive. Throughout, P values were corrected for multiple testing by the Benjamini-Hochberg method, and q < 0.25 was considered significant for genome-level discovery (exploratory threshold). Where a result is described as significant in the text or figure legends, the threshold is stated (q < 0.05 for the shifted-genome counts in Fig. 4j). Cage was not modeled in the microbiome analyses because the design is longitudinal: every outcome was expressed as change from each mouse’s own baseline, which removes stable cage-level differences. Cohort entered as a permutation stratum (PERMANOVA) or random effect (MaAsLin3), and mouse as a random effect. After the interaction, mice were housed with treatment-matched cagemates, and each mouse’s change is relative to its own baseline. One wild-type cohort was excluded from all analyses because tissue from its control arm failed quality control and the control arm was repeated in a separate cohort.

## Data and code availability

Raw metabolomics files are deposited at MassIVE (MSV000101572). All other data, including CyTOF and metagenomic sequencing data, will be deposited in central repositories for access. Analysis scripts and per-feature result tables are deposited with the manuscript.

## Notes

### Competing Interest Statement

The authors have declared no competing interest.

