## Supplemental Figures and Tables for "Empathic pain elicits brain–body state matching in mice": 2026-12-10 FINAL Bioarxiv Physiology Supplement MS.pdf

### Supplementary figures

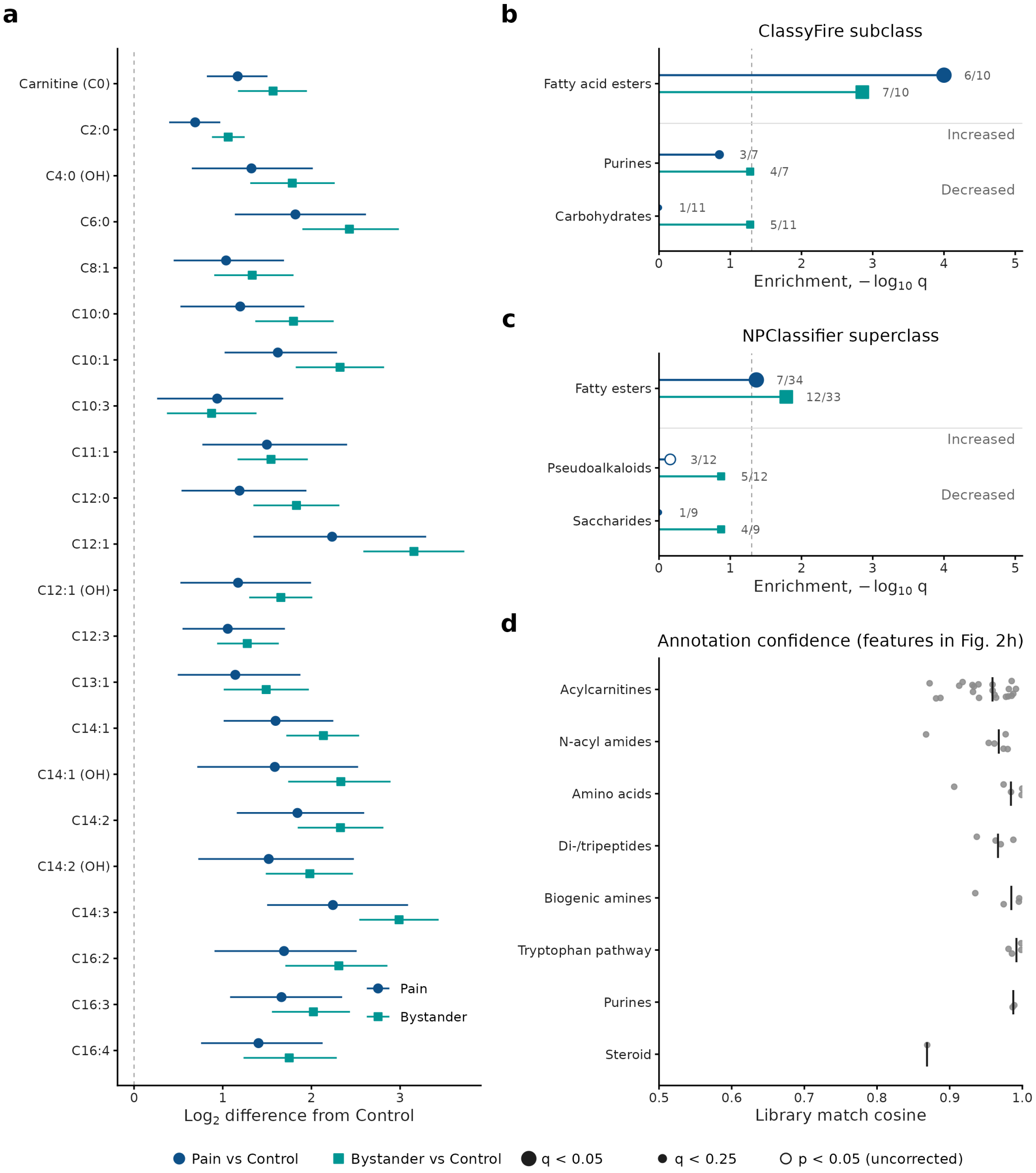



**Supplementary Figure S1 |** Acylcarnitine shifts, chemical class enrichment, and annotation confidence for the serum metabolome. (a) Log2 difference from Control for all 22 annotated acylcarnitines at 0h, ordered by acyl chain length (free carnitine, C0, first). Circles show Pain and squares Bystander, with 95% percentile bootstrap intervals (4,000 resamples). All 22 acylcarnitine estimates were positive in both groups ($p < 0.05$ in both groups for 20 of 22; cage-model Wald z, uncorrected). (b) Class enrichment among serum features with annotated structures, using ClassyFire subclass labels. Points show enrichment (-log10 q) of features that were higher (Increased) or lower (Decreased) than Control ($q < 0.1$) in Pain (circles) or Bystander (squares) (one-sided Fisher exact test, Benjamini-Hochberg correction across classes within each direction and contrast). Labels give changed features over features in the class. Large filled points, $q < 0.05$; small filled points, $q < 0.25$; open points, $p < 0.05$ uncorrected. Dashed line, $q = 0.05$. (c) The same analysis using NPClassifier superclass labels. Only classes with $q < 0.15$ in either contrast are shown. ClassyFire classified 274 and NPClassifier 301 of the 358 features with library structures; features without a label were excluded. (d) Annotation confidence. Library-match cosine for each annotated feature shown in Fig. 2h (n = 47 features [confirm: Fig. 2h shows 52]), by class; bars mark the median (overall median 0.97, range 0.87 to 1.00). All identities are putative (GNPS2 library spectral matches).

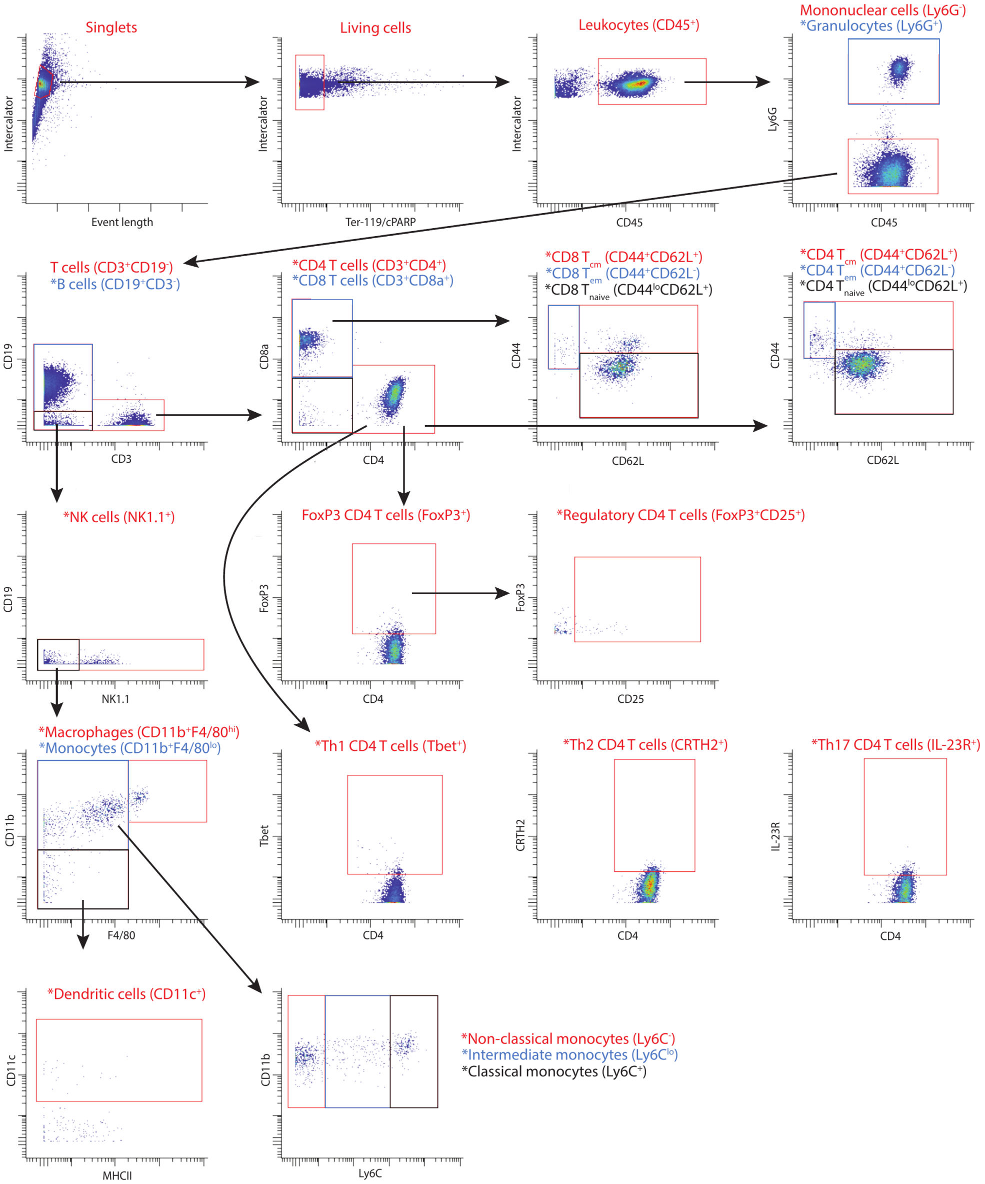


**Supplementary Figure S2 |** Gating strategy for mass cytometry analyses of cell frequencies and functional marker expression. Singlet, live CD45+ cells were gated as shown, with arrows indicating the parent gate of each plot. Boxes and population names share a color (red, blue or black). Asterisks mark the populations used in analyses.

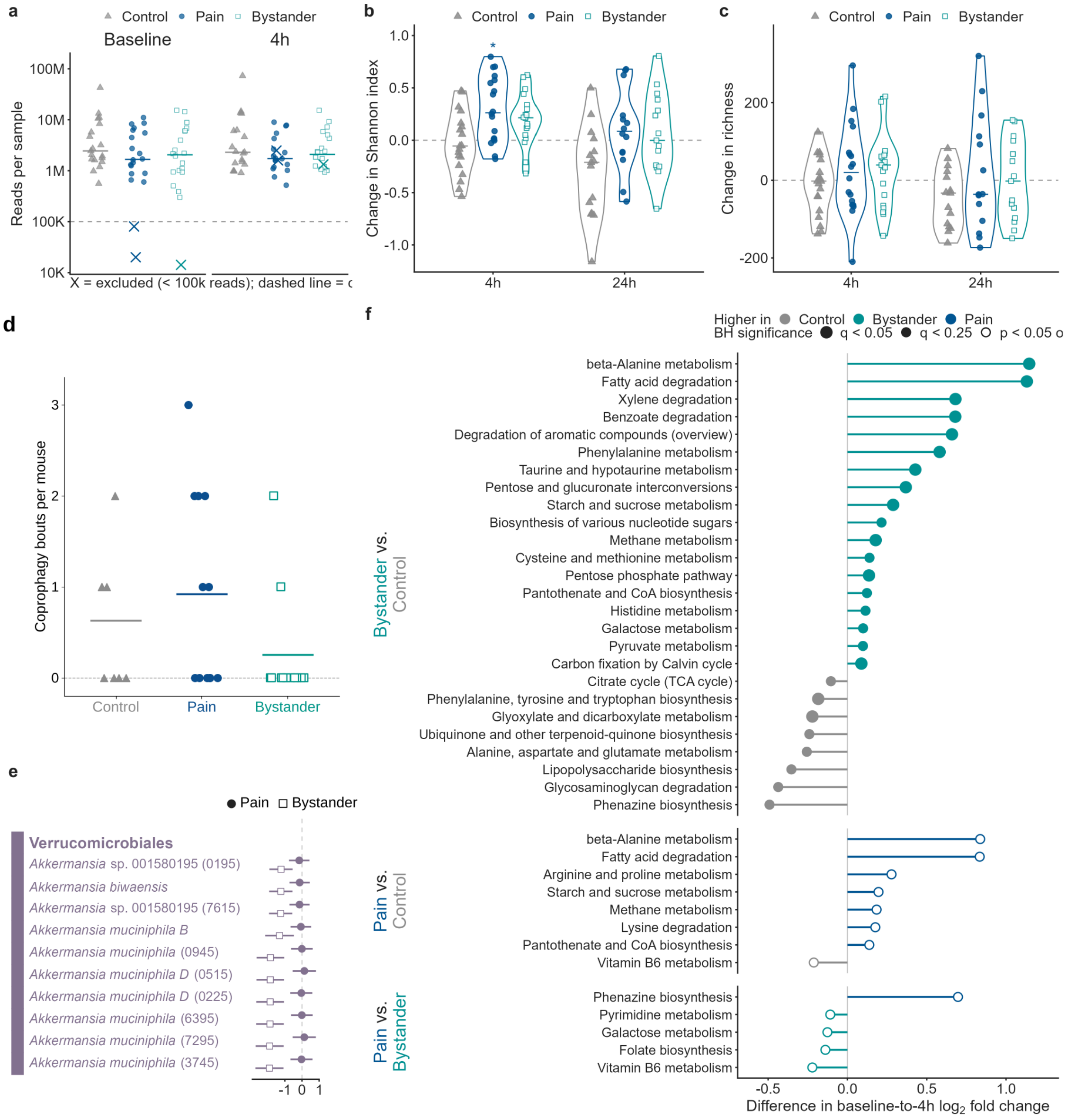


**Supplementary Figure S3 |** Additional gut microbiome analyses. (a) Sequencing depth (reads per sample) at baseline and 4h for control, pain, and bystander mice. Crosses mark samples excluded for fewer than 100,000 reads; the dashed line marks this threshold. (b,c) Change from each mouse’s baseline in Shannon diversity (b) and richness (c) at 4h and 24h. Richness is the number of genomes detected after rarefying to a common depth (339,962 reads), and Shannon diversity is the natural-log Shannon index on raw counts. Violins show the distribution and points show individual mice. (d) Number of coprophagy bouts scored from video for each mouse, including mice with no bouts (control $n = 8$, pain $n = 12$, bystander $n = 12$). Points show individual mice and horizontal lines show group means. (e) Baseline-to-4h log2 fold change for individual Akkermansia genomes within Verrucomicrobiales in pain and bystander mice. (f) Pathway-level differences in baseline-to-4h log2 fold change for bystander versus control, pain versus control, and pain versus bystander. Point fill indicates BH-adjusted significance ($q < 0.05$, $q < 0.25$, or $p < 0.05$ only) and color indicates the group with the higher value.

**Supplementary Table S1 | Planned pairwise contrasts for Figure 1f.** Object density divided by the five-region reference composite, normalized within animal. Pooled within-group error term, $df = 8$, uncorrected. $n = 4$ control, 4 pain, 3 bystander. Delta is the difference between group means. *$p < 0.05$, **$p < 0.01$, ***$p < 0.001$.

| Region | Comparison | Mean ± SEM (1) | Mean ± SEM (2) | Δ | t | df | p | Sig. | n |
|---|---|---|---|---|---|---|---|---|---|
| NTS | Control vs Pain | 1.035 ± 0.165 | 1.780 ± 0.130 | 0.7449 | 3.845 | 8 | 0.0049 | ** | 4, 4 |
| NTS | Control vs Bystander | 1.035 ± 0.165 | 1.599 ± 0.110 | 0.564 | 2.695 | 8 | 0.0273 | * | 4, 3 |
| NTS | Pain vs Bystander | 1.780 ± 0.130 | 1.599 ± 0.110 | -0.1809 | -0.864 | 8 | 0.4125 | n.s. | 4, 3 |
| AP | Control vs Pain | 1.862 ± 0.691 | 1.799 ± 0.387 | -0.0634 | -0.087 | 8 | 0.9326 | n.s. | 4, 4 |
| AP | Control vs Bystander | 1.862 ± 0.691 | 1.346 ± 0.391 | -0.5164 | -0.658 | 8 | 0.5289 | n.s. | 4, 3 |
| AP | Pain vs Bystander | 1.799 ± 0.387 | 1.346 ± 0.391 | -0.453 | -0.577 | 8 | 0.5796 | n.s. | 4, 3 |
| SFO | Control vs Pain | 0.852 ± 0.190 | 1.207 ± 0.313 | 0.3552 | 0.86 | 8 | 0.4148 | n.s. | 4, 4 |
| SFO | Control vs Bystander | 0.852 ± 0.190 | 1.795 ± 0.432 | 0.9429 | 2.114 | 8 | 0.0675 | n.s. | 4, 3 |
| SFO | Pain vs Bystander | 1.207 ± 0.313 | 1.795 ± 0.432 | 0.5877 | 1.317 | 8 | 0.2242 | n.s. | 4, 3 |
| PB | Control vs Pain | 0.907 ± 0.076 | 1.237 ± 0.081 | 0.3297 | 2.498 | 8 | 0.0370 | * | 4, 4 |
| PB | Control vs Bystander | 0.907 ± 0.076 | 1.027 ± 0.148 | 0.12 | 0.842 | 8 | 0.4243 | n.s. | 4, 3 |
| PB | Pain vs Bystander | 1.237 ± 0.081 | 1.027 ± 0.148 | -0.2097 | -1.471 | 8 | 0.1794 | n.s. | 4, 3 |
| VISC | Control vs Pain | 0.455 ± 0.040 | 0.614 ± 0.067 | 0.1588 | 2.072 | 8 | 0.0720 | n.s. | 4, 4 |
| VISC | Control vs Bystander | 0.455 ± 0.040 | 0.591 ± 0.059 | 0.1359 | 1.642 | 8 | 0.1392 | n.s. | 4, 3 |
| VISC | Pain vs Bystander | 0.614 ± 0.067 | 0.591 ± 0.059 | -0.0229 | -0.276 | 8 | 0.7894 | n.s. | 4, 3 |
| PVH | Control vs Pain | 2.511 ± 0.232 | 3.974 ± 0.438 | 1.4631 | 3.072 | 8 | 0.0153 | * | 4, 4 |
| PVH | Control vs Bystander | 2.511 ± 0.232 | 3.216 ± 0.337 | 0.7053 | 1.371 | 8 | 0.2076 | n.s. | 4, 3 |
| PVH | Pain vs Bystander | 3.974 ± 0.438 | 3.216 ± 0.337 | -0.7578 | -1.473 | 8 | 0.1789 | n.s. | 4, 3 |
| SO | Control vs Pain | 0.940 ± 0.443 | 1.410 ± 0.096 | 0.4703 | 1.158 | 8 | 0.2802 | n.s. | 4, 4 |
| SO | Control vs Bystander | 0.940 ± 0.443 | 0.582 ± 0.168 | -0.3574 | -0.815 | 8 | 0.4388 | n.s. | 4, 3 |
| SO | Pain vs Bystander | 1.410 ± 0.096 | 0.582 ± 0.168 | -0.8277 | -1.887 | 8 | 0.0959 | n.s. | 4, 3 |
| ARC | Control vs Pain | 1.227 ± 0.398 | 1.455 ± 0.159 | 0.228 | 0.603 | 8 | 0.5632 | n.s. | 4, 4 |
| ARC | Control vs Bystander | 1.227 ± 0.398 | 0.822 ± 0.119 | -0.4044 | -0.99 | 8 | 0.3511 | n.s. | 4, 3 |
| ARC | Pain vs Bystander | 1.455 ± 0.159 | 0.822 ± 0.119 | -0.6324 | -1.548 | 8 | 0.1601 | n.s. | 4, 3 |
| DMX | Control vs Pain | 0.484 ± 0.113 | 1.334 ± 0.215 | 0.8497 | 3.322 | 8 | 0.0105 | * | 4, 4 |
| DMX | Control vs Bystander | 0.484 ± 0.113 | 0.872 ± 0.237 | 0.3879 | 1.404 | 8 | 0.1979 | n.s. | 4, 3 |
| DMX | Pain vs Bystander | 1.334 ± 0.215 | 0.872 ± 0.237 | -0.4619 | -1.672 | 8 | 0.1331 | n.s. | 4, 3 |
| AMB | Control vs Pain | 0.810 ± 0.095 | 0.244 ± 0.106 | -0.5655 | -3.427 | 8 | 0.0090 | ** | 4, 4 |
| AMB | Control vs Bystander | 0.810 ± 0.095 | 0.227 ± 0.179 | -0.5828 | -3.269 | 8 | 0.0114 | * | 4, 3 |
| AMB | Pain vs Bystander | 0.244 ± 0.106 | 0.227 ± 0.179 | -0.0173 | -0.097 | 8 | 0.9253 | n.s. | 4, 3 |
| Barr | Control vs Pain | 0.794 ± 0.153 | 1.405 ± 0.558 | 0.6112 | 1.181 | 8 | 0.2717 | n.s. | 4, 4 |
| Barr | Control vs Bystander | 0.794 ± 0.153 | 0.210 ± 0.210 | -0.5838 | -1.044 | 8 | 0.3270 | n.s. | 4, 3 |
| Barr | Pain vs Bystander | 1.405 ± 0.558 | 0.210 ± 0.210 | -1.1949 | -2.137 | 8 | 0.0651 | n.s. | 4, 3 |
| DMH | Control vs Pain | 2.457 ± 0.118 | 2.728 ± 0.010 | 0.2711 | 2.416 | 8 | 0.0421 | * | 4, 4 |
| DMH | Control vs Bystander | 2.457 ± 0.118 | 2.087 ± 0.075 | -0.3702 | -3.054 | 8 | 0.0157 | * | 4, 3 |
| DMH | Pain vs Bystander | 2.728 ± 0.010 | 2.087 ± 0.075 | -0.6413 | -5.291 | 8 | 7.36e-04 | *** | 4, 3 |
| RPA | Control vs Pain | 0.832 ± 0.109 | 0.826 ± 0.086 | -0.0059 | -0.045 | 8 | 0.9648 | n.s. | 4, 4 |
| RPA | Control vs Bystander | 0.832 ± 0.109 | 0.333 ± 0.076 | -0.4982 | -3.571 | 8 | 0.0073 | ** | 4, 3 |
| RPA | Pain vs Bystander | 0.826 ± 0.086 | 0.333 ± 0.076 | -0.4924 | -3.528 | 8 | 0.0077 | ** | 4, 3 |
| RO | Control vs Pain | 0.162 ± 0.123 | 0.426 ± 0.048 | 0.2639 | 2.064 | 8 | 0.0729 | n.s. | 4, 4 |
| RO | Control vs Bystander | 0.162 ± 0.123 | 0.299 ± 0.092 | 0.1367 | 0.99 | 8 | 0.3510 | n.s. | 4, 3 |
| RO | Pain vs Bystander | 0.426 ± 0.048 | 0.299 ± 0.092 | -0.1271 | -0.92 | 8 | 0.3842 | n.s. | 4, 3 |

**Supplementary Table S2 | Mass cytometry antibody panel.** Barcoding reagents, antibody targets, metal isotope tags, marker class and staining compartment for the 46-plex whole-blood panel. Antibodies were conjugated in-house with the MaxPAR kit.

| Target | Manufacturer | Isotope | Clone | Class | Description | Staining |
|---|---|---|---|---|---|---|
| Barcode 1 | Trace Sciences | 102Pd | | Barcode | | Intracellular |
| Barcode 2 | Trace Sciences | 104Pd | | Barcode | | Intracellular |
| Barcode 3 | Trace Sciences | 105Pd | | Barcode | | Intracellular |
| Barcode 4 | Trace Sciences | 106Pd | | Barcode | | Intracellular |
| Barcode 5 | Trace Sciences | 108Pd | | Barcode | | Intracellular |
| Barcode 6 | Trace Sciences | 110Pd | | Barcode | | Intracellular |
| cPARP | | 113In | | Functional | Apoptosis | Intracellular |
| CD44 | | 139La | | Functional | Activation/memory | Surface |
| CD86 | | 164Dy | | Functional | Antigen-presenting cell costimulatory molecule | Surface |
| CD27 | | 167Er | | Functional | Lymphocyte activation and differentiation | Surface |
| PD1 | | 173Yb | | Functional | Inhibitory immune checkpoint receptor | Surface |
| CPT1a | | 148Nd | | Metabolic | Fatty-acid oxidation enzyme | Surface |
| IDO1 | | 169Er | | Metabolic | Tryptophan-catabolizing, immunoregulatory enzyme | Intracellular |
| ChAT | | 174Yb | | Metabolic | Acetylcholine-synthesizing enzyme | Intracellular |
| COMT | | 147Sm | | Monoamine machinery | Catecholamine-metabolizing enzyme | Intracellular |
| AADC | | 158Gd | | Monoamine machinery | Dopamine and serotonin synthesizing enzyme | Intracellular |
| SERT | | 168Er | | Monoamine machinery | Serotonin transporter | Intracellular |
| HTR7 | | 170Er | | Monoamine machinery | Serotonin receptor | Intracellular |
| CD45 | | 89Y | | Phenotype | Leukocytes | Surface |
| TER119 | | 113In | | Phenotype | Erythroid | Surface |
| CD19 | | 115In | | Phenotype | B cells | Surface |
| Ly6G | | 141Pr | | Phenotype | Neutrophils | Surface |
| CD11c | | 142Nd | | Phenotype | Dendritic cells | Surface |
| CD11b | | 143Nd | | Phenotype | Myeloid cells | Surface |
| CRTH2 | | 144Nd | | Phenotype | Type 2 Helper T cells | Surface |
| CD4 | | 145Nd | | Phenotype | Helper T cells | Surface |
| CD8a | | 146Nd | | Phenotype | Cytotoxic T cells | Surface |
| CD3 | | 152Sm | | Phenotype | T cells | Surface |
| FoxP3 | | 156Gd | | Phenotype | Regulatory T cells | Intracellular |
| CD25 | | 157Gd | | Phenotype | Regulatory T cells | Surface |
| TCRγδ | | 159Tb | | Phenotype | γδ T cells | Surface |
| CD62L | | 160Gd | | Phenotype | Lymphocyte homing | Surface |
| Ly6C | | 162Dy | | Phenotype | Monocyte subtyping | Surface |
| Tbet | | 163Dy | | Phenotype | Type 1 Helper T cells | Intracellular |
| NK1.1 | | 165Ho | | Phenotype | NK cells | Surface |
| F4/80 | | 172Yb | | Phenotype | Macrophages | Intracellular |
| IL-23R | | 175Lu | | Phenotype | Type 17 Helper T cells | Surface |
| B220 | | 176Lu | | Phenotype | B cells | Surface |
| MHCII | | 209Bi | | Phenotype | Antigen presentation | Surface |

| Target | Manufacturer | Isotope | Clone | Class | Description | Staining |
|---|---|---|---|---|---|---|
| pCREB | | 149Sm | | Signaling | Activated CREB; transcriptional signaling | Intracellular |
| pSTAT5 | | 150Nd | | Signaling | Activated STAT5; cytokine signaling | Intracellular |
| pP38 | | 151Eu | | Signaling | Activated p38 MAPK; stress/inflammatory signaling | Intracellular |
| pSTAT1 | | 153Eu | | Signaling | Activated STAT1; interferon signaling | Intracellular |
| pSTAT3 | | 154Sm | | Signaling | Activated STAT3; cytokine signaling | Intracellular |
| pRPS6 | | 155Gd | | Signaling | Activated RPS6; mTOR pathway activity | Intracellular |
| pNFkB | | 166Er | | Signaling | Activated NF-κB; inflammatory signaling | Intracellular |
| pERK1/2 | | 171Yb | | Signaling | Activated ERK1/2; MAPK pathway activity | Intracellular |

**Supplementary Table S3 | Statistical analyses by panel.** Test, sample size, correction family, significance notation and reported statistics for each panel with a statistical comparison; panels without statistics (schematics, images, UMAPs, descriptive plots) are omitted. Unless stated otherwise, n is the number of mice, mixed models were fit in R (v4.5.1) and behavioral analyses were run in GraphPad Prism 11.

| Fig. | Panel | Measure | n | Test | Correction and family | Notation | Statistics reported |
|---|---|---|---|---|---|---|---|
| 1 | b | Mechanical threshold, baseline to 24h | 44 per group at baseline and 0h; 28 at 4h; 16 at 24h | Two-way repeated-measures ANOVA or mixed-effects model (time × group); GraphPad Prism 11 | Holm-Šídák comparisons to control | $*p<0.05$, $**p<0.01$, $***p<0.001$, $****p<0.0001$ (uncorrected) | Time: $F (3, 293.9) = 18.14$, $p < 0.0001$<br>Treatment: $F (2, 139.5) = 14.98$, $p < 0.0001$<br>Interaction: $F (6, 294.4) = 4.207$, $p < 0.0001$ |
| 1 | c | Mechanical threshold at 0h | 44 per group | One-way ANOVA; GraphPad Prism 11 | Holm-Šídák comparisons to control | $*p<0.05$, $**p<0.01$, $***p<0.001$, $****p<0.0001$ (uncorrected) | $F (2,29) = 20.72$ $p < 0.0001$ |
| 1 | f | TRAP object density per region, relative to the five-region reference | 4 control, 4 pain, 3 bystander | Planned pairwise contrasts (control vs pain, control vs bystander, pain vs bystander) against a pooled within-group error term, df = 8 | None across the 14 nodes; Benjamini-Hochberg across all 42 contrasts is given in Supplementary Table S1 | $*p<0.05$, $**p<0.01$, $***p<0.001$ (uncorrected) | Reference: mean density across ectorhinal area, dentate gyrus, dorsal lateral geniculate, caudoputamen and superficial layers of the superior colliculus. Total objects across the eleven brains ranged from 29 (RO) to 3,521 (VISC); regions with few objects are counting-limited (Poisson dispersion index 0.4 to 1.1). All 42 contrasts: Supplementary Table S1. |
| 2 | b | Mechanical threshold, baseline to 0h | 8 per group | Two-way repeated-measures ANOVA; GraphPad Prism 11 | Holm-Šídák comparisons to control | $*p<0.05$, $**p<0.01$, $***p<0.001$, $****p<0.0001$ (uncorrected) | Time: $F (1, 21) = 9.531$, $p = 0.0056$<br>Treatment: $F (2, 21) = 1.083$, $p =0.3568$<br>Interaction: $F (2, 21) = 2.024$, $p =0.1570$ |
| 2 | c | Mechanical threshold at 0h | 8 per group | One-way ANOVA; GraphPad Prism 11 | Holm-Šídák comparisons to control | $*p<0.05$, $**p<0.01$, $***p<0.001$, $****p<0.0001$ (uncorrected) | $F (2,21) = 4.870$ $p = 0.018$ |
| 2 | d | PCA of the 4,406 serum features detected in all 24 mice | 8 per group (24 mice, six home cages) | PERMANOVA, 9,999 permutations | None | p | PC1 27.8%, PC2 8.9%; $R^2 = 0.285$, $p = 0.0001$. |
| 2 | e to g | Differential serum features: pain vs control (e), bystander vs control (f), bystander vs pain (g); 6,396 features with at least four values in every group | 8 per group (24 mice, six home cages) | $y \sim group + (1 \mid cage)$ on centered log2 values; Wald z p values | Benjamini-Hochberg within each contrast | Colored points $q < 0.05$ | Features lower and higher in the first-named group at $q < 0.05$: 838 (337, 501), 1,288 (521, 767) and 13 (2, 11); with Satterthwaite degrees of freedom, 281, 606 and 0. No feature robustly differed between pain and bystander mice: within-cage Welch tests gave 4 features at $q < 0.05$ (none under Satterthwaite) and a within-cage PERMANOVA gave $p = 0.40$. |
| 2 | h | Log2 difference from control for 52 annotated metabolites | 8 per group | Cage model (as in e to g); 95% percentile bootstrap confidence interval of the group mean difference | None | $*p<0.05$, $**p<0.01$, $***p<0.001$, $****p<0.0001$ (uncorrected) | Stars give the cage-model p. |
| 2 | i | Overlap of features differing from control | 8 per group | Intersection of the q-significant sets from e and f | Benjamini-Hochberg within contrast; $q < 0.10$ | $q < 0.10$ | 1,119 pain, 1,678 bystander and 939 shared (180 and 739 unique); every shared feature changed in the same direction. |

| Fig. | Panel | Measure | n | Test | Correction and family | Notation | Statistics reported |
|---|---|---|---|---|---|---|---|
| 2 | j to n | Log2 abundance: GABA C3:0 (j), Glu C3:0 (k), tryptophan to LNAA ratio (l), Trp C2:0 (m), tryptophan (n) | 8 per group | Cage model, y ~ group + (1 \| cage); Wald z p | None | *$p<0.05$, **$p<0.01$, ***$p<0.001$, ****$p<0.0001$ (uncorrected) | |
| 2 | o | Log2 tryptophan against log2 mean LNAA (valine, methionine, phenylalanine, isoleucine) | 24 mice, 8 per group | tryptophan ~ LNAA pool + group + (1 \| cage); joint likelihood-ratio test | None | *$p<0.05$, **$p<0.01$, ***$p<0.001$, ****$p<0.0001$ (uncorrected) | Group intercepts: pain +0.77 (Wald z p = 4.8 × 10−7, Satterthwaite p = 0.0019); bystander +0.86 (p = 1.8 × 10−8 and 0.0010); joint likelihood-ratio p = 5.5 × 10−4. The same model underlies panel l. |
| 3 | b | Mechanical threshold, baseline and 0h | 8 per group | As Fig. 1b: repeated-measures ANOVA or mixed-effects model; GraphPad Prism 11 | Holm-Šídák comparisons to control | **$p<0.01$, *$p<0.05$ | |
| 3 | c | Mechanical threshold at 4h | 8 per group | As Fig. 1c: one-way ANOVA; GraphPad Prism 11 | Holm-Šídák comparisons to control | **$p<0.01$, *$p<0.05$ | |
| 3 | e | Leukocyte composition (% of leukocytes), 22 populations | 8 per group per time point; 0h and 4h are separate animals (six home cages each) | Linear mixed model per population, composition ~ group + (1 \| cage); Satterthwaite degrees of freedom | Benjamini-Hochberg within time point across 66 tests (22 populations × 3 contrasts) | * vs control, # vs pain; $q < 0.05$ | No population differed at 0h. At 4h, bystander differed from control in B cells and granulocytes; pain differed from control in CD4+ and CD8+ T cells, B cells, monocytes and granulocytes; bystander differed from pain in CD4+ T cells and monocytes. |
| 3 | f to k | Marker median intensity per population (432 population × marker pairs) at 0h (f to h) and 4h (i to k) | 8 per group per time point | Linear mixed model, data ~ group + (1 \| cage); Satterthwaite degrees of freedom | Benjamini-Hochberg within time point and contrast | Dark $q < 0.05$; light $p < 0.05$ only | Pairs lower \| higher in the first-named group at $q < 0.05$ (pain vs control, bystander vs control, bystander vs pain): 0h 0\|0, 0\|1, 0\|0; 4h 23\|3, 0\|0, 2\|65. At $p < 0.05$ only: 0h 2\|26, 1\|32, 0\|0; 4h 101\|9, 7\|6, 9\|94. |
| 3 | l, m | Marker effects by population at 0h (l) and 4h (m): pain vs control and bystander vs control | 8 per group per time point | Same per-time-point mixed model as f to k; mean and 95% confidence interval | Filled symbols and heat map: Benjamini-Hochberg q; asterisks: none | Filled $q < 0.05$, open otherwise; asterisks *$p<0.05$, **$p<0.01$, ***$p<0.001$ (nominal) | Heat map shows the q value for bystander vs pain, one column per time point. |
| 3 | n, o | Bystander effect against pain effect for each pair at 0h (n) and 4h (o) | 432 pairs; 132 highlighted (SERT, COMT, DDC, HTR7, IDO1, CPT1a) | Spearman ρ, Lin's concordance correlation coefficient, Deming regression; slope intervals by cluster bootstrap resampling whole populations, 2,000 resamples | None | Printed slopes are Deming slopes for the 132 highlighted pairs | 132 pairs: 0h $ρ = 0.88$, concordance 0.96, Deming slope 1.00 (95% CI 0.91 to 1.09); 4h $ρ = 0.68$, concordance 0.55, slope 0.45 (0.41 to 0.49). All 432 pairs: slope 0.99 (0.95 to 1.04) at 0h and 0.59 (0.49 to 0.71) at 4h; concordance 0.85 and 0.69; Pearson r = 0.85 and 0.83. |
| 3 | p to w | Marker median intensity per animal: SERT in CD4+ T cells (p) and B cells (q, v), IDO1 in granulocytes (t), pNF-κB in CD4+ T cells (u), pS6 in CD4+ T cells (r), CD25 in granulocytes (s), CPT1a in CD8+ T cells (w) | 8 per group per time point | Per-time-point mixed model, data ~ group + (1 \| cage); Satterthwaite degrees of freedom | None for the stars (nominal p); Benjamini-Hochberg within time point for q | *$p<0.05$, **$p<0.01$, ***$p<0.001$, ****$p<0.0001$ (uncorrected) | Panels p, q, t, u at 0h; r, s, v, w at 4h. Brackets in p, q and v mark the compared groups and give the nominal p. |
| 4 | b | Mechanical threshold at baseline, 0, 4 and 24h (left) and at 0h (right) | With baseline and 4h value: 19 control, 20 pain, 20 bystander; at 24h, 15, 16, 16 | Two-way repeated-measures ANOVA or mixed-effects model (time × group), left; one-way ANOVA, right; GraphPad Prism 11 | Holm-Šídák comparisons to control | *$p<0.05$, **$p<0.01$, ***$p<0.001$, ****$p<0.0001$ (uncorrected) | |

| Fig. | Panel | Measure | n | Test | Correction and family | Notation | Statistics reported |
|---|---|---|---|---|---|---|---|
| 4 | c | Principal coordinates analysis of Bray-Curtis distances | 56 mice: 19 control, 18 pain, 19 bystander | PERMANOVA on baseline-to-4-hr shift vectors, 9,999 permutations within cohort; dispersion by betadisper | Holm across three pairs | p | Three mice with fewer than 100,000 reads in a baseline or 4h sample were excluded (two pain, one bystander). Control vs pain $R^2 = 0.12$, $p = 0.018$; control vs bystander $R^2 = 0.18$, $p = 0.0003$; pain vs bystander $R^2 = 0.04$, $p = 0.15$. Dispersion did not differ (betadisper $p = 0.86$). |
| 4 | d | Bray-Curtis shift from baseline to 4h per mouse | The same 56 mice | Rank ANCOVA, rank(shift) ~ cohort + group | Holm | Stars show unadjusted p | Unadjusted p: control vs bystander 0.0026, control vs pain 0.011, pain vs bystander 0.76; Holm-adjusted 0.008, 0.022 and 0.76. |
| 4 | f to h | Log2 change from each mouse's own baseline in Lachnospirales (f), Oscillospirales (g) and Bacteroidales (h) | 4h: 19 control, 20 pain, 20 bystander; 24h: 15, 16, 16 | log2 change ~ group + (1 \| cohort), each group against control at each time point | Benjamini-Hochberg across the 12 tests shown | *$q<0.05$, **$q<0.01$ | |
| 4 | i | Pain against bystander change from control (log2 difference-in-differences, MaAsLin3), 125 genomes | 125 genomes | Spearman correlation; permutation test with labels permuted within cohort | None | p | $\rho = 0.87$, permutation $p = 0.012$; Theil-Sen slope 1.15. Both axes subtract the same control arm and genomes are not independent, so the correlation is inflated by shared control noise. |
| 4 | j | MaAsLin3 difference-in-differences at 4h relative to control, genomes with the largest bystander estimates | 125 genomes | MaAsLin3; coefficient ± 1 standard error | Benjamini-Hochberg across 125 genomes within contrast | *$q<0.05$, **$q<0.01$ | In bystanders 73 of 125 genomes had $q < 0.05$; in pain mice none did (smallest $q = 0.067$), although 73 had $q < 0.10$. |
| 4 | k | KEGG pathways with the lowest q in bystanders, plus two tryptophan-related pathways | Cohort-adjusted model | Model with cohort; log2 change versus control with 95% confidence intervals | Benjamini-Hochberg within each contrast | *$q<0.05$, **$q<0.01$ | |
| 4 | l, m | Bystander minus pain estimate against the mean of the two, for genomes with butyrate production (l) or tryptophan biosynthesis (m) capacity in Lachnospirales and Oscillospirales | 38 (l) and 48 (m) genomes | Wilcoxon signed-rank test of the difference against zero | None | p | l: mean difference 0.14, p = 2.0 × 10−7; m: 0.10, p = 5.8 × 10−7. Grey band, mean ± 1.96 SD. Control is shared by both contrasts, so correlations are inflated and genomes are not independent. |
| 5 | a to d | Pain against bystander effect per feature: serum at 0h (a), immune markers at 0h (b) and 4h (c), fecal genomes at 4h (d) | 6,396 features (a); 432 pairs (b, c); 125 genomes (d) | Spearman $\rho$; permutation of group labels across mice | None | p | $\rho = 0.86$ (a), 0.79 (b), 0.78 (c), 0.87 (d). Serum (a): cages respected (two control and four exposed cages assigned in all 15 ways; pain and bystander mice reassigned within exposed cages in all 1,296 ways; 19,440 arrangements), null median $\rho = 0.66$, $p = 0.030$. Genomes (d): labels permuted within cohort, $p = 0.012$. Immune (b, c): labels permuted across mice without restriction by cage, $p = 0.014$ (b) and 0.027 (c); 5,000 permutations. Both axes subtract the same control arm, so the null is not zero. |
| 5 | e, f | Percentage of features with equivalent (e) or different (f) pain and bystander effects across bounds | As in a to d | Two one-sided tests; 90% confidence interval within or outside ±bound; normal approximation | None | Vertical line, 0.5× (conservative bound) | At 0.5×, 0 to 7% of features were equivalent; at 2×, 45 to 66% of metabolite and immune features and 49% of microbial genomes at 4h were (serum: 0.4% at 0.5×, 11.6% at 1×, 49.3% at 2×). |

| Fig. | Panel | Measure | n | Test | Correction and family | Notation | Statistics reported |
|---|---|---|---|---|---|---|---|
| 5 | g to j | Effect versus control for pain and bystander mice on tryptophan, 5-HT and fatty acid oxidation measures: serum 0h (g), immune cells 0h (h) and 4h (i), gut metagenome 4h (j) | As in a to d | Serum: cage-model Wald z (cohort J); immune: Welch t on the per-mouse mean over populations; gut: coefficient over standard error | None | * $p < 0.05$ ($\lvert\text{statistic}\rvert > 1.96$), uncorrected; color scale 4 to −4 | Serum: Trp higher in both groups ($z = 2.93$ pain, 3.66 bystander); Kyn/Trp lower in bystanders (−3.73) and not significantly changed in pain mice (−0.93); 5-HT/Trp (−0.54, −2.21) and indole/Trp (−0.43, −2.64) followed the same pattern. |
